# AlphaGenome-Predicted Molecular Sensitivity Characterizes Human Gene Architecture Beyond Sequence Composition and Evolutionary Conservation

**DOI:** 10.64898/2026.12.30.777617

**Authors:** Hui-Qi Qu, Hakon Hakonarson

**Author notes:** Correspondence: Dr. Hakon Hakonarson, Center for Applied Genomics, 3615 Civic Center Blvd, Abramson Building, Philadelphia, PA 19104, United States of America.

## Abstract

We examined whether molecular sensitivity to nucleotide substitutions as predicted by AlphaGenome provides functional information about human genes beyond sequence composition and evolutionary conservation. In this study, molecular sensitivity at each nucleotide position was defined as the mean predicted molecular effect of the three alternative nucleotides. We analyzed 24,747,345 single-nucleotide substitutions in 698 protein-coding genes and 500 other genomic regions using regulatory molecular features from the AlphaGenome Atlas. Predicted molecular sensitivity varied systematically across functional compartments within genes. It distinguished authentic transcription start sites and splice donors from sites with comparable nucleotide and dinucleotide composition and evolutionary conservation. The greater molecular sensitivity at transcription start sites and splice donors persisted after accounting for predicted transcriptional activity. Evolutionary conservation further distinguished coding-frame organization. Using these genomic signatures, we characterized two putative coding ORFs proposed by Claude Conjectures. *LINC03112* exhibited evolutionary constraints characteristic of protein-coding sequences and elevated chromatin contact sensitivity. *LINC01278* showed prominent transcription-associated and chromatin accessibility sensitivity within its proposed coding sequence, with coding-position conservation exceeding that of most noncoding reference segments. Our findings establish AlphaGenome molecular sensitivity profiling as an additional source of functional information for characterizing human genes.

## Introduction

More than two decades after the completion of the Human Genome Project (Collins et al. 2003), the catalog of human protein-coding genes is often regarded as largely complete. However, two recently published conjectures from Claude Conjectures propose previously unrecognized protein-coding sequences within annotated long noncoding RNA (lncRNA) genes (Anthropic 2026). This also raises the issue that our understanding of the functional architecture of known human genes remains incomplete. The old problem of human gene characterization now deserves renewed attention. It has relied on DNA sequence, evolutionary conservation, and experimental evidence of transcription and translation. Computational gene prediction methods recognize sequence features associated with promoters, splice junctions, and coding regions, and comparative genomic methods identify evolutionary constraint (Stanke et al. 2006; Lin et al. 2011). Despite extensive transcriptomic and proteomic data, the coding potential of many human transcripts, particularly those containing short open reading frames (ORFs), remains uncertain (Mudge et al. 2022; Frankish et al. 2023).

The development of genomic artificial intelligence (AI) offers new opportunities to revisit human gene architecture. Early models such as DeepSEA predicted the effects of noncoding variants on chromatin features (Zhou and Troyanskaya 2015). Enformer and Borzoi extended these capabilities to gene expression and RNA processing (Avsec et al. 2021; Linder et al. 2025). With AlphaGenome, we can perform *in silico* mutagenesis experiments to investigate the effects of nucleotide substitutions on transcription, chromatin accessibility (Thurman et al. 2012; Buenrostro et al. 2013), histone modifications (Barski et al. 2007), transcription factor binding (Johnson et al. 2007), chromatin interactions (Lieberman-Aiden et al. 2009; Hsieh et al. 2015), and RNA processing (Avsec et al. 2026). The AlphaGenome Atlas provides precomputed variant scores for systematic nucleotide-level sensitivity profiling (Cheng et al. 2026). The sensitivity of these molecular processes to nucleotide substitutions might reveal previously unrecognized properties of human genes.

The two proposed protein-coding ORFs in *LINC03112* (Conjecture 25) and *LINC01278* (Conjecture 220) provide an opportunity to explore the value of molecular sensitivity profiling in human gene characterization. Ribosome profiling has identified translated ORFs outside annotated coding sequences, including in transcripts classified as lncRNAs (Ingolia et al. 2009; Mudge et al. 2022). Although regulatory activity within an ORF does not establish its protein-coding function, molecular sensitivity and evolutionary conservation may provide different types of information about its functional organization. AlphaGenome, trained on experimental functional genomic data from Encyclopedia of DNA Elements (ENCODE) (Moore et al. 2020), Genotype-Tissue Expression (GTEx) (GTEx Consortium 2020), 4D Nucleome (Dekker et al. 2017), and Functional Annotation of the Mammalian Genome 5 (FANTOM5) (Forrest et al. 2014), provides an opportunity to investigate the molecular characteristics of these proposed ORFs.

In this study, we first investigated molecular sensitivity across the functional compartments of annotated protein-coding genes. We examined whether molecular sensitivity distinguishes authentic transcription start sites (TSSs) and splice donors after accounting for nucleotide and dinucleotide composition, evolutionary conservation, and predicted transcriptional activity. We further investigated whether regulatory molecular sensitivity reflects the coding-frame organization of protein-coding genes. Based on these findings, we examined the molecular and evolutionary characteristics of the proposed ORFs in *LINC03112* and *LINC01278*.

## Methods

### Study design and molecular sensitivity

In accordance with the AlphaGenome terms of use, no machine learning models were trained using AlphaGenome outputs. We selected two nonoverlapping cohorts of 100 isolated protein-coding genes for discovery and replication, with 498 additional coding genes for confirmation, including 259 outside the original reference homology components. All coding genes had canonical transcripts with three to eight exons. Five additional categories (lncRNA, pseudogene, enhancer-containing, random intergenic and intergenic regions matched for guanine–cytosine (GC) content) each comprised 100 regions. Reference sequences and annotations were obtained from Genome Reference Consortium human build 38 (GRCh38) (Schneider et al. 2017) and Ensembl release 112 (Harrison et al. 2024) (Figure 1; Supplementary Tables S1 and S17). Reference sequences were extracted using SAMtools (Danecek et al. 2021) or indexed FASTA access.

**Figure 1.**
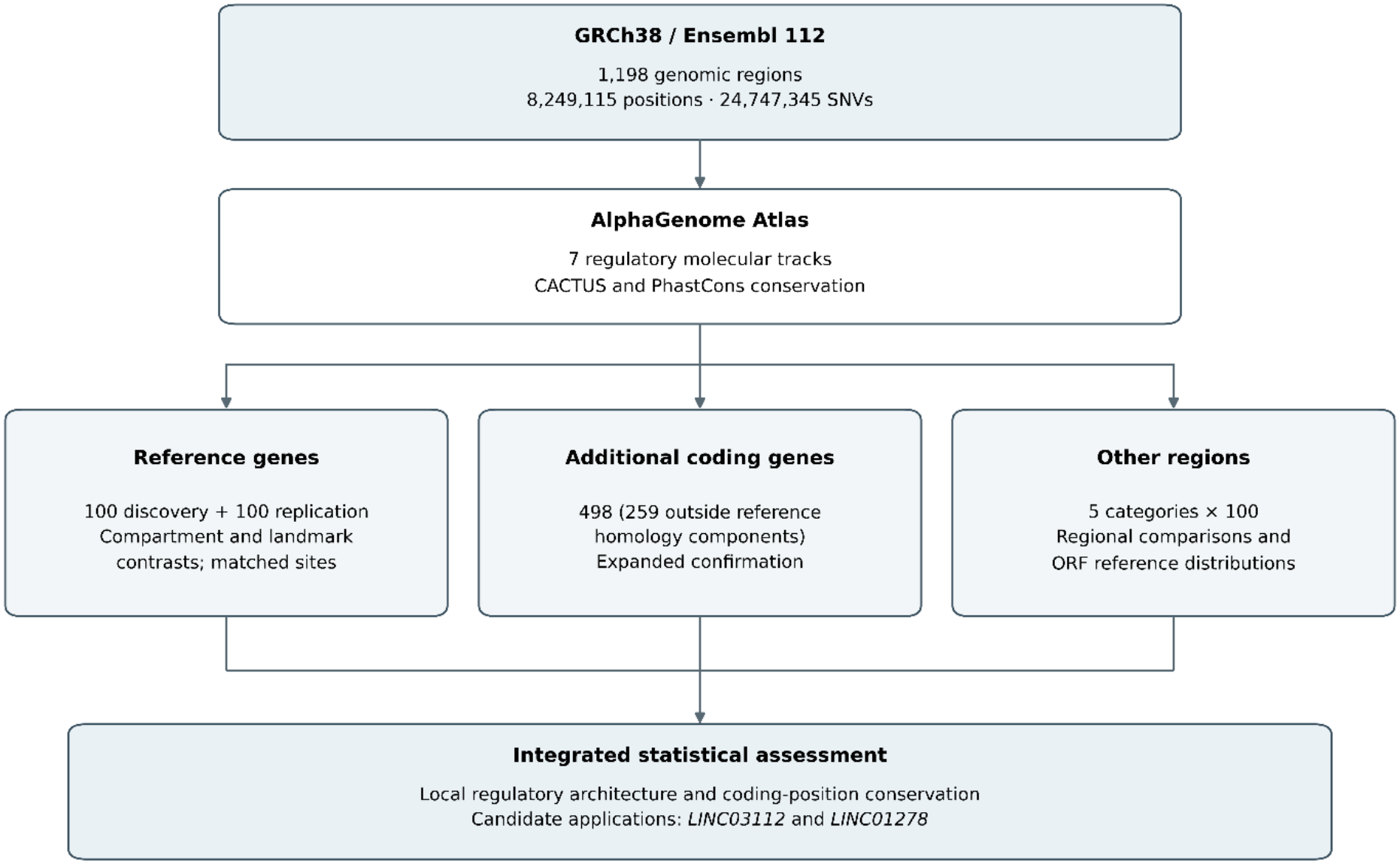
Study Design. All possible SNVs were examined across 1,198 human genomic regions, including 698 annotated protein-coding genes and 500 other genomic regions. Two reference gene cohorts were used for discovery and replication, with additional genes for confirmation. Molecular sensitivity and evolutionary conservation were further examined in two proposed protein-coding ORFs.

All three possible single-nucleotide variants (SNVs) at each unambiguous nucleotide within the selected extended regions were scored using the AlphaGenome Atlas (Cheng et al. 2026). Molecular sensitivity was defined as the mean of the three alternative-allele scores for each of seven regulatory features: assay for transposase-accessible chromatin (ATAC), deoxyribonuclease I (DNase) hypersensitivity, chromatin contacts, transcription factor binding, histone modifications, cap analysis of gene expression (CAGE) and precision nuclear run-on with cap selection (PRO-cap). CAGE identifies transcription start sites and quantifies promoter usage by sequencing the 5′ ends of capped transcripts (Shiraki et al. 2003). PRO-cap maps transcription initiation sites at nucleotide resolution by capturing the 5′ ends of nascent capped transcripts (Mahat et al. 2016). Explicit splicing and protein-consequence predictors were excluded. CACTUS (Pollard et al. 2010; Sullivan et al. 2023) and PhastCons (Siepel et al. 2005) conservation were examined separately (Supplementary Table S2).

### Gene architecture

We compared mean within-region fractional ranks between functional compartments (upstream and downstream intervals, untranslated regions (UTRs), coding sequences and introns), excluding positions within 10 base pairs (bp) of annotated landmarks. Spatial autocorrelation and cross-track overlap were assessed in the reference genes. Regional specificity was examined across the six genomic categories after sequence balancing. Profiles were aligned around TSSs, transcription end sites (TESs) and splice junctions. Local enrichment within ±10 bp of each landmark was evaluated against circularly shifted profiles (Gel et al. 2016). Translation boundaries were examined according to their proximity to regulatory landmarks.

Authentic TSSs and canonical GT splice donors were compared with control sites in the same gene region. Control weights were optimized independently of molecular outcomes to balance nucleotide and dinucleotide composition and conservation. Selected comparisons were further adjusted for predicted reference CAGE or PRO-cap activity. Coding-frame organization was evaluated by comparing mean ranks at the first two codon positions with those at the third, accounting for local sequence composition through reference-base and trinucleotide standardization.

### Statistical analyses

Genes were the inferential units. Cluster bootstrap confidence intervals (Field and Welsh 2007) and sign-flip tests accounted separately for chromosome and homology clustering. Primary matched-landmark and coding-position analyses additionally used simulation-calibrated inference for crossed dependencies, based on multiway clustering variance estimation (Cameron et al. 2011). Empirical P values were calculated using the plus-one correction (Phipson and Smyth 2010). Sequence homology was assessed using BLASTN (Camacho et al. 2009).

Sensitivity analyses examined alternative homology definitions and repeat-content restrictions. Holm correction was applied within testing families (Holm 1979). Molecular coding-position equivalence was assessed using fractional-rank margins of ±0.01, ±0.02 and ±0.05. Expanded confirmation required concordant direction and adjusted P < 0.05 for selected reference findings. Computational analyses were performed in Python using NumPy (Harris et al. 2020), pandas (McKinney 2010), and SciPy (Virtanen et al. 2020). Data visualization was performed using Matplotlib (Hunter 2007).

### Candidate ORF characterization

The proposed ORFs in *LINC03112* and *LINC01278* were verified against the genomic sequence and examined for recovery in annotated transcripts. Molecular sensitivity and conservation within each ORF and around its translation boundaries were compared with surrounding sequences and reference genes. Conservation and molecular scores were compared between predicted coding consequences. Coding-position contrasts were evaluated against length-matched coding and noncoding segments, including noncoding ORFs of the same peptide length. Detailed selection, matching, statistical procedures and computational implementation are provided in Supplementary Methods.

## Results

### Molecular sensitivity and gene architecture

The full dataset comprised 698 protein-coding genes and 500 other genomic regions, covering 24,747,345 SNVs (Figure 1; Table 1). Molecular sensitivity showed stronger short-range autocorrelation than conservation and substantial overlap across molecular tracks (Supplementary Figures S6 and S7). Functional compartments exhibited distinct molecular sensitivity profiles, with particularly high transcription initiation sensitivity in proximal upstream regions and 5′ UTRs (Figure 2).

**Figure 2.**
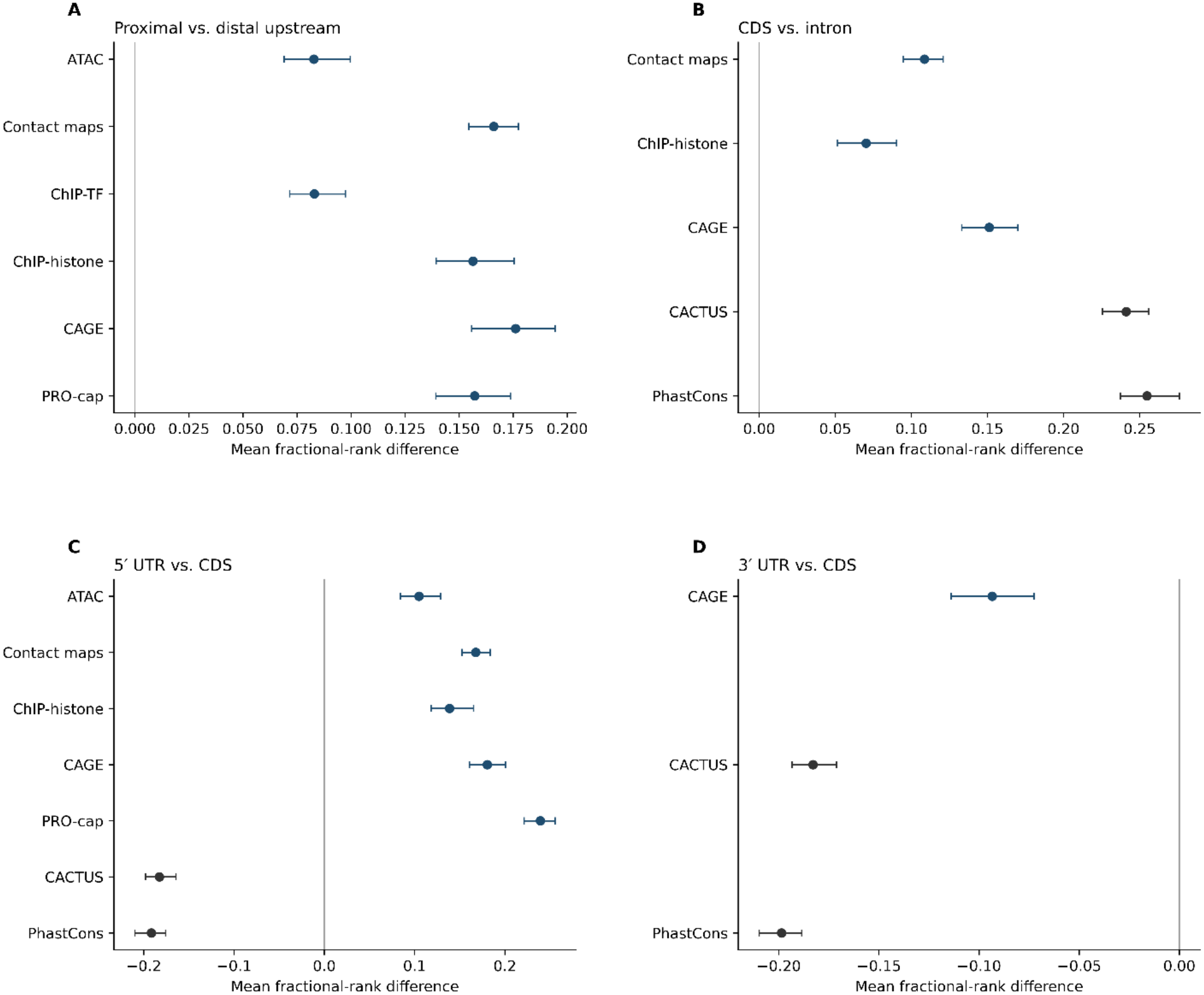
Molecular Sensitivity across Functional Compartments of Human Genes. Comparisons in the expanded population of 498 protein-coding genes. (A) Proximal versus distal upstream regions. (B) Coding sequences versus introns. (C) 5′ UTRs versus coding sequences. (D) 3′ UTRs versus coding sequences. Points represent mean fractional-rank differences, with chromosome-cluster 95% confidence intervals.

**Table 1.** Characteristics of Protein-Coding Reference Gene Cohorts.

| **Characteristic** | **Discovery** | **Replication** |
|---|---|---|
| **Number of genes** | 100 | 100 |
| **Median gene length (bp)** | 3,379.5 | 3,618.0 |
| **Median number of exons** | 4 | 4 |
| **Median region length (bp)** | 5,379.5 | 5,618.0 |
| **Mean regional GC content (%)** | 51.85 | 53.49 |
| **Number of SNVs** | 1,663,881 | 1,675,443 |

As expected, all seven molecular tracks showed significant enrichment at TSSs in both reference cohorts. Significant enrichment of CAGE, PRO-cap, chromatin contact and histone modification sensitivity was also observed at splice donors (Figure 3). Molecular sensitivity profiles were highly reproducible between cohorts, with correlations of 0.916-0.947 at TSSs and 0.819-0.972 at splice donors (Supplementary Table S7). Of particular interest, authentic splice donors showed greater CAGE and chromatin contact sensitivity than unused GT sites with comparable nucleotide and dinucleotide composition and evolutionary conservation. The corresponding mean rank differences were 0.151 and 0.146 for CAGE and 0.131 and 0.135 for chromatin contacts in the discovery and replication cohorts, respectively. Similar matched comparisons identified greater CAGE and PRO-cap sensitivity at authentic TSSs. All four associations remained significant across alternative statistical analyses (Figure 4; Supplementary Tables S3 and S13).

**Figure 3.**
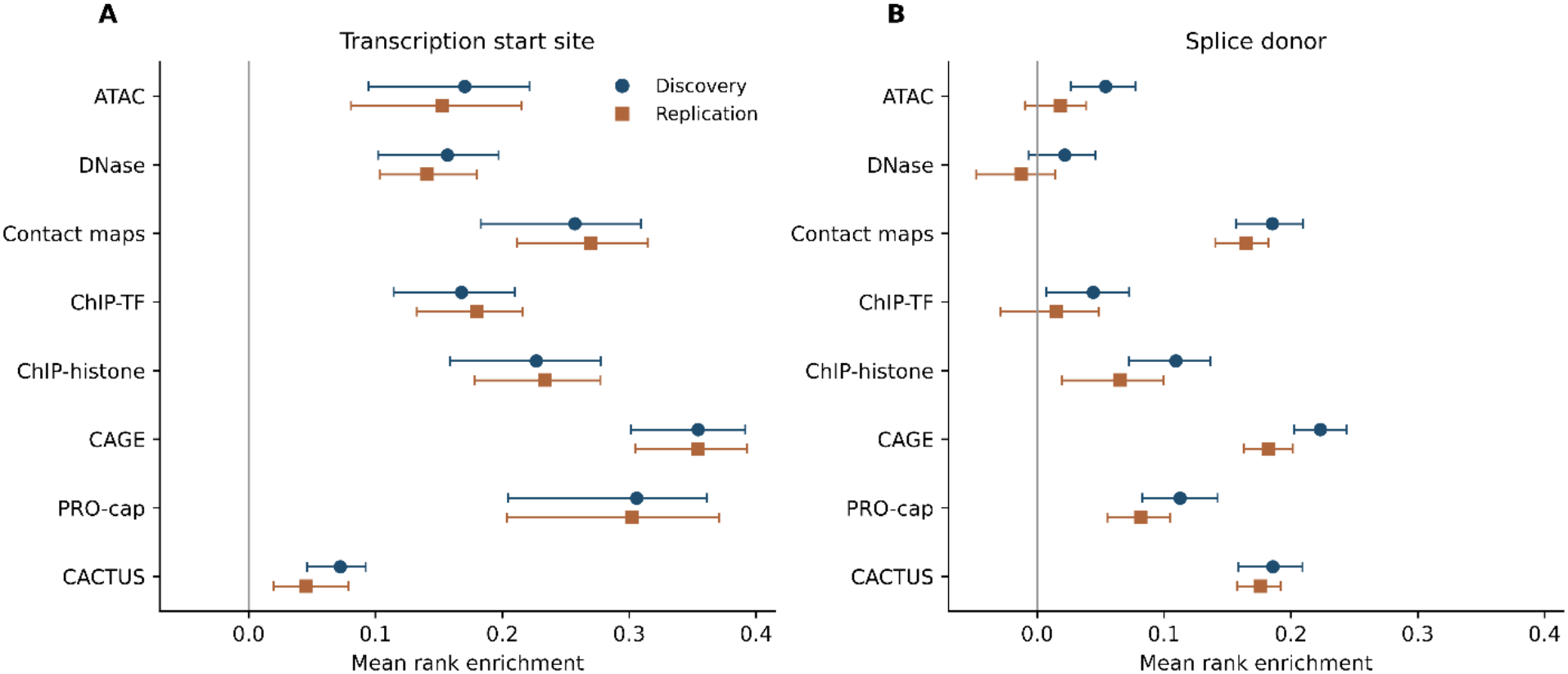
Molecular Sensitivity at TSSs and Splice Donors. (A) TSSs. (B) Splice donors. Enrichment within 10 bp of each landmark was assessed relative to randomly shifted sensitivity profiles within the same gene region. The discovery and replication cohorts each comprised 100 protein-coding genes. Error bars represent chromosome-block bootstrap 95% confidence intervals.

**Figure 4.**
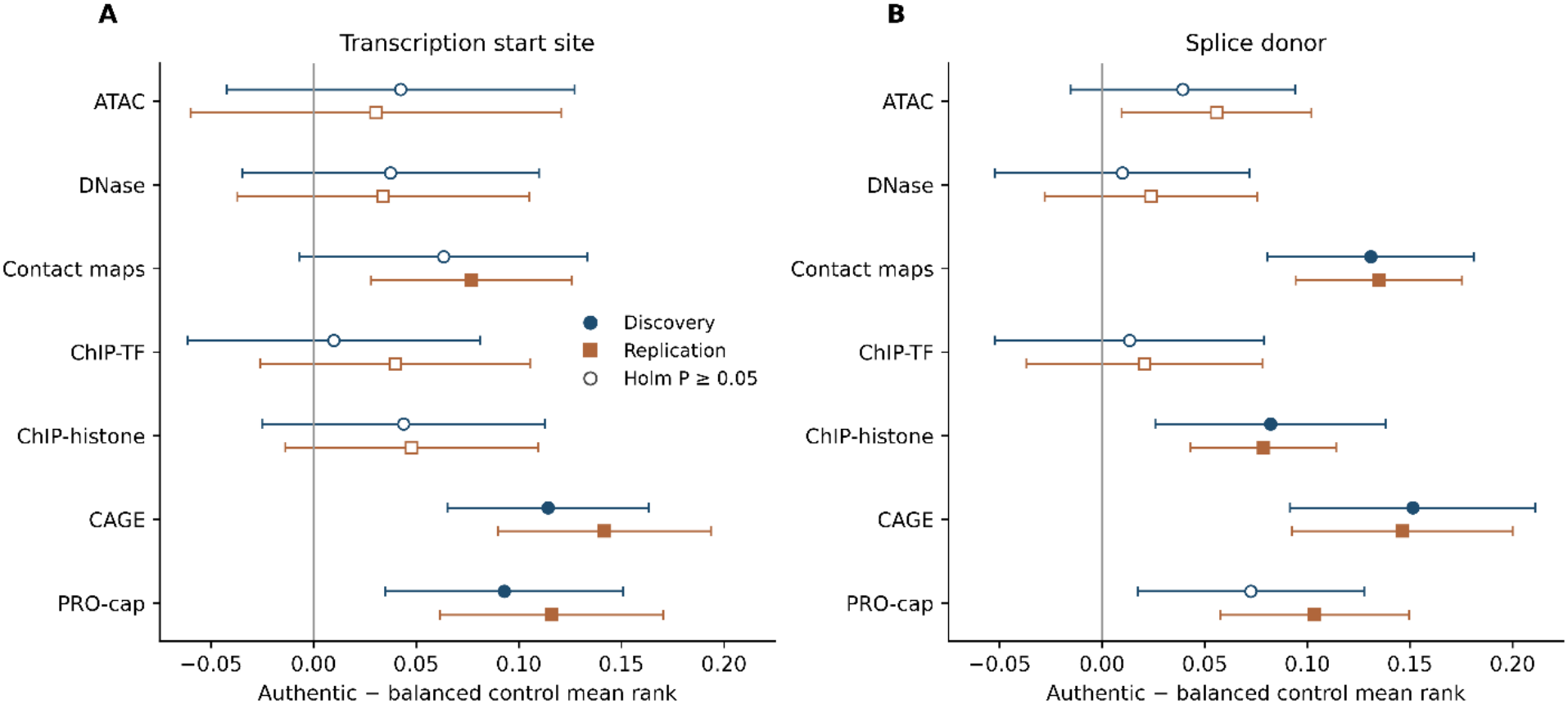
Molecular Sensitivity at Regulatory Landmarks after Accounting for Sequence Composition and Evolutionary Conservation. Mean rank differences between authentic regulatory landmarks and matched control sites in the discovery and replication cohorts. Filled symbols indicate statistical significance after Holm correction (P < 0.05). Error bars represent nominal variance-sum 95% confidence intervals. Statistical details are provided in Supplementary Table S13.

### Molecular sensitivity beyond reference activity and coding-frame organization

The greater CAGE sensitivity at authentic splice donors remained significant after balancing predicted transcriptional activity, including in the analysis incorporating eight activity summaries. The CAGE and PRO-cap associations at TSSs also persisted after activity adjustment (Figure 5; adjusted P = 0.00070-0.02035). Complete activity balance was not achieved, particularly at TSSs (Supplementary Table S18).

**Figure 5.**
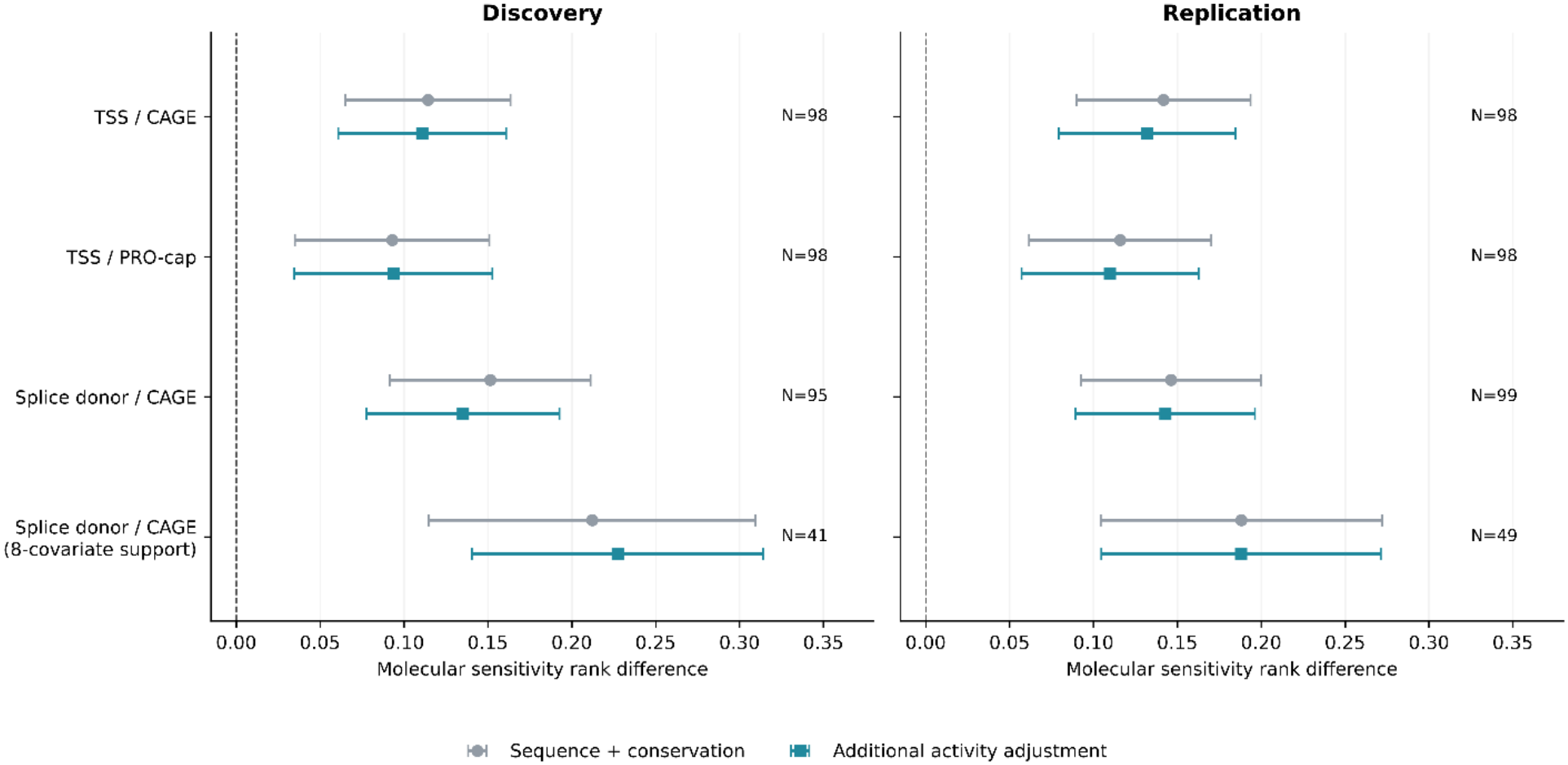
Molecular Sensitivity at Regulatory Landmarks after Adjustment for Predicted Transcriptional Activity. Mean rank differences between authentic TSSs or splice donors and matched control sites before and after activity adjustment. CORE3 and the restricted donor analysis accounted for three and eight activity measures, respectively. Error bars encompass the 95% confidence intervals obtained under the two homology definitions. All adjusted associations remained significant after Holm correction.

Evolutionary conservation showed pronounced coding-position differentiation across all four gene populations, with significant rank contrasts of 0.118-0.307 after trinucleotide standardization. In contrast, regulatory molecular contrasts were below 0.007 in absolute magnitude, with all seven tracks satisfying the equivalence margin of ±0.02 (Figure 6). CAGE sensitivity near translation start and stop codons was significantly associated with proximity to regulatory landmarks. Conservation remained significantly enriched at isolated translation boundaries. Both expanded populations confirmed 77 of the 78 selected reference endpoints (Supplementary Table S5).

**Figure 6.**
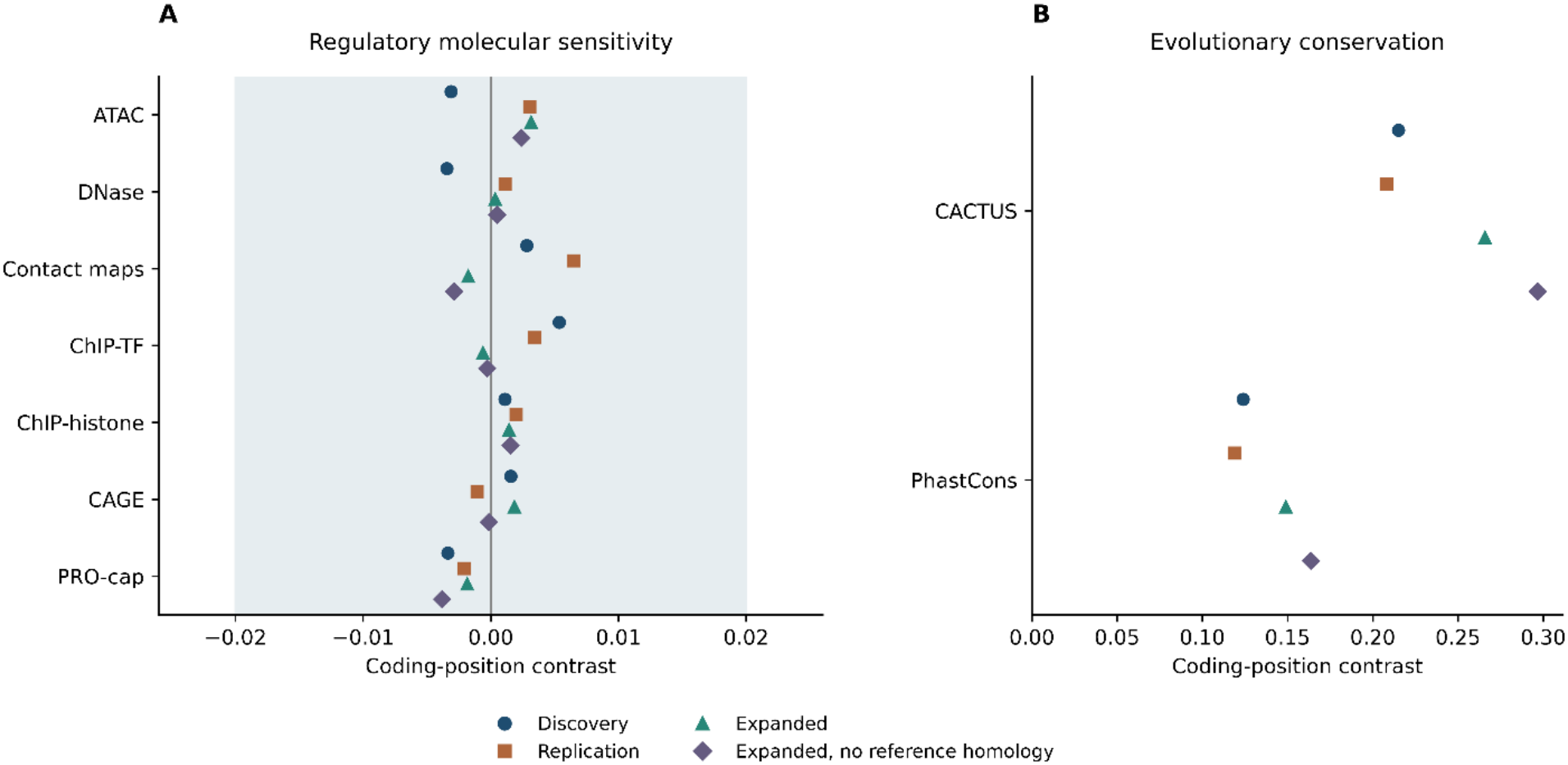
Molecular Sensitivity and Evolutionary Conservation across Codon Positions. Mean fractional-rank differences between the first two codon positions and the third position after trinucleotide standardization. Results are shown for the discovery, replication and two expanded gene populations. The shaded area indicates the equivalence margin of ±0.02. Note the different horizontal scales for molecular sensitivity and conservation.

### Candidate ORFs

The proposed ORFs in *LINC03112* and *LINC01278* encode putative proteins of 42 and 89 amino acids, respectively. The proposed *LINC03112* ORF was absent from all nine Ensembl-annotated transcript isoforms examined, whereas the *LINC01278* ORF was present in seven of 40 isoforms. The two ORFs exhibited distinct molecular sensitivity profiles. Chromatin contact sensitivity was elevated within the *LINC03112* ORF, whereas sensitivity in the other six molecular tracks was lower than in the surrounding sequences. The *LINC01278* ORF showed elevated sensitivity in five molecular tracks, particularly CAGE, PRO-cap and DNase (Figure 7A; Table 2).

**Figure 7.**
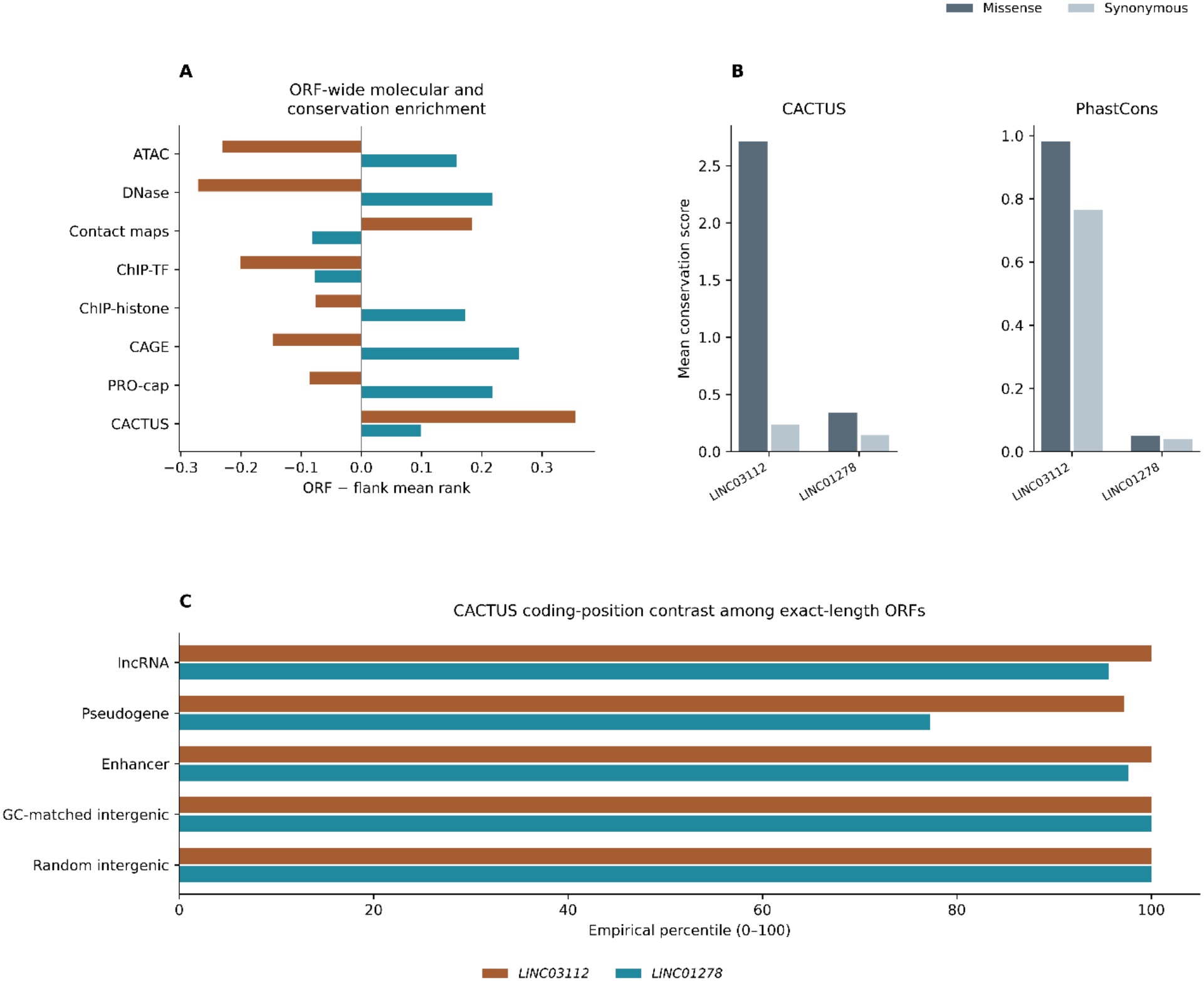
Molecular and Evolutionary Characteristics of the Proposed ORFs in *LINC03112* and *LINC01278*. (A) Mean fractional-rank differences between each ORF and its surrounding sequence for seven molecular features and CACTUS conservation. (B) Evolutionary conservation at sites of predicted missense and synonymous substitutions. (C) Percentiles of coding-position conservation contrasts relative to ORFs of the same length in five noncoding reference categories.

**Table 2.** Integrated Molecular and Evolutionary Evidence for the Proposed *LINC03112* and *LINC01278* ORFs.

| **Characteristic** | ***LINC03112*** | ***LINC01278*** |
|---|---|---|
| **ORF-wide molecular and evolutionary enrichment** |  |  |
| **Number of enriched molecular tracks (out of 7)** | 1 | 5 |
| **Mean molecular rank difference** | −0.1184 | 0.1242 |
| **Conservation rank difference** | 0.3555 | 0.0993 |
| **Translation start codon** |  |  |
| **Mean molecular percentile** | 13.29 | 52.14 |
| **Conservation percentile** | 95 | 62 |
| **Translation stop codon** |  |  |
| **Mean molecular percentile** | 19.00 | 88.43 |
| **Conservation percentile** | 80 | 29 |
| **CACTUS 241-way conservation** |  |  |
| **Missense substitutions** | 2.7129 | 0.3395 |
| **Synonymous substitutions** | 0.2349 | 0.1434 |
| **Missense-synonymous difference** | 2.4780 | 0.1961 |
| **PhastCons 470-way conservation** |  |  |
| **Missense substitutions** | 0.9819 | 0.0503 |
| **Synonymous substitutions** | 0.7644 | 0.0394 |
| **Missense-synonymous difference** | 0.2175 | 0.0109 |
| **Internal ORF (initiation and termination excluded)** |  |  |
| **Length (bp)** | 123 | 264 |
| **CACTUS mean fractional rank** | 0.82803 | 0.58622 |
| **PhastCons mean fractional rank** | 0.91881 | 0.69276 |
| **CACTUS coding-position contrast** | 0.25836 | 0.07711 |
| **PhastCons coding-position contrast** | 0.06656 | 0.02174 |
| **CACTUS contrast: annotated coding segment percentile** | 60.06 | 15.45 |
| **Exact-length ORF control regions** | 310 | 95 |
| **Strict sequence-matched ORF control regions** | 0 | 2 |

*LINC03112* exhibited strong evolutionary differentiation between predicted missense and synonymous substitutions, with a CACTUS score difference of 2.478 compared with 0.196 for *LINC01278* (Figure 7B). Their coding-position conservation contrasts ranked at the 60th and 15th percentiles of length-matched annotated coding segments, respectively. Against same-length noncoding ORFs, *LINC03112* ranked at or above the 97th percentile across all five reference categories, while *LINC01278* ranked at the 95.65th percentile against lncRNA ORFs (Figure 7C). Local comparisons further identified elevated CAGE and PRO-cap sensitivity within *LINC01278*. Neither candidate yielded a balanced activity-adjusted comparison. Detailed estimates, secondary findings and diagnostic analyses are provided in Supplementary Results.

## Discussion

Systematic *in silico* mutagenesis allows us to examine human gene architecture through the molecular consequences of nucleotide substitutions. Experimental saturation mutagenesis has demonstrated that individual nucleotides within a regulatory element differ substantially in their functional importance (Patwardhan et al. 2009; Kircher et al. 2019). AlphaGenome allows us to extend such investigations across human genes and multiple molecular processes (Avsec et al. 2026; Cheng et al. 2026). We found that molecular sensitivity distinguished authentic regulatory landmarks from sequences with comparable nucleotide composition and evolutionary conservation.

### Molecular sensitivity at splice donors

One of our unexpected findings was the greater CAGE and chromatin contact sensitivity at authentic splice donors compared with unused GT sites. These associations were reproducible across gene cohorts after accounting for sequence composition and evolutionary conservation. The coupling of transcription and splicing has been studied extensively, particularly the influence of chromatin structure and transcriptional kinetics on splice-site selection (Luco et al. 2010; Naftelberg et al. 2015). Experimental studies have demonstrated that promoter-proximal splice donors can enhance transcription and promote the recruitment of basal transcription initiation factors (Furger et al. 2002; Damgaard et al. 2008). Physical interactions between promoters and splice donors have also been demonstrated in yeast (Moabbi et al. 2012). Our findings suggest that the sensitivity of transcription initiation and chromatin organization to sequence changes at splice donors may be a more general characteristic of human gene architecture. The predicted CAGE effects may involve transcription initiation elsewhere within the gene. Experimental mutagenesis of splice-donor sequences, with simultaneous measurements of transcription, RNA processing and chromatin contacts, would help determine whether these effects are mediated by splicing or arise from other regulatory functions of the underlying DNA sequence.

### Molecular sensitivity as a characteristic of gene architecture

Two sequences with comparable transcriptional activity may differ considerably in their sensitivity to nucleotide substitutions. In our study, the greater CAGE sensitivity at authentic splice donors persisted after adjustment for eight measures of predicted reference activity in the restricted gene populations. The CAGE and PRO-cap associations at TSSs also persisted after activity adjustment, with substantial residual differences in predicted activity. These observations suggest that genomic sequences with modest molecular activity may contain nucleotides critical to regulatory function. Such sequences may have received little attention in functional genomic studies based primarily on measurements of molecular activity.

The relationship between molecular sensitivity and evolutionary conservation was particularly informative within coding sequences. Evolutionary differentiation between codon positions is an established characteristic of protein-coding sequences (Lin et al. 2011). In our study, this differentiation remained pronounced after accounting for trinucleotide composition, while the corresponding differences in all seven regulatory molecular features were negligible within the analytical equivalence margin. Our previous genome-wide study demonstrated that genetic variation within 5′ UTRs can influence translational efficiency and protein abundance independently of mRNA abundance (Li et al. 2013). Translation initiation is influenced by the nucleotide sequence surrounding the start codon (Kozak 1987). Stop codon recognition is essential for translation termination and ribosome recycling (Hellen 2018). We further found that CAGE sensitivity near translation start and stop codons was associated with the proximity of regulatory landmarks. Evolutionary conservation remained enriched at isolated translation boundaries. Thus, the regulatory molecular features examined in this study largely captured aspects of gene architecture other than coding-frame organization. This distinction becomes important in the characterization of short ORFs, where a relatively short stretch of DNA may have both regulatory and protein-coding functions.

### Molecular and evolutionary characterization of candidate protein-coding ORFs

The two ORFs proposed by Claude Conjectures present quite different cases. The proposed 42-amino-acid coding sequence in *LINC03112* exhibited coding-position conservation comparable to that of established protein-coding sequences of similar length. Its coding-position conservation contrast exceeded that of nearly all same-length ORFs in the five noncoding reference categories. Comparative genomic analysis of codon substitution patterns using PhyloCSF would allow a more direct assessment of protein-level selection (Lin et al. 2011). Chromatin contacts were the only molecular feature with elevated sensitivity within this ORF, suggesting a possible function in chromatin organization in addition to its proposed protein-coding function. The immediate experimental priority is to establish its transcript structure, since none of the nine examined Ensembl transcript isoforms contains the proposed ORF.

The proposed 89-amino-acid coding sequence in *LINC01278* appears to have a more extensive regulatory role. Molecular sensitivity was particularly high for CAGE, PRO-cap and DNase within the proposed coding sequence. Its evolutionary coding-position differentiation was relatively weak compared with annotated protein-coding sequences but exceeded that of most same-length ORFs in the lncRNA reference regions. Previous experimental studies have demonstrated that genomic loci annotated as lncRNA genes can regulate gene expression through their DNA regulatory elements, transcription and RNA splicing (Engreitz et al. 2016). Seven annotated transcript isoforms contain the proposed *LINC01278* ORF, permitting direct investigation of its translation through ribosome profiling and targeted proteomic studies (Ingolia et al. 2009; Mudge et al. 2022). The high sensitivity of transcription initiation and chromatin accessibility within the ORF warrants investigation of alternative promoter activity and its relationship to the expression of the proposed peptide.

The search for previously unrecognized protein-coding genes has understandably focused on evidence of translation and evolutionary coding constraint. AlphaGenome revealed distinct regulatory characteristics of the two proposed ORFs. In *LINC03112*, the combination of coding-position conservation and selective chromatin contact sensitivity suggests that the same nucleotide sequence may be subject to evolutionary constraints imposed by both protein-coding function and chromatin organization. In *LINC01278*, the pronounced sensitivity of transcription initiation and chromatin accessibility raises the possibility that evolutionary constraint on the proposed coding sequence may arise partly from its DNA regulatory function. Distinguishing selection on the encoded peptide from selection on the regulatory properties of the underlying DNA sequence may be particularly important in establishing the biological functions of short ORFs.

## Limitations

Our analyses were based on molecular effects predicted by AlphaGenome. Potential information leakage through shared genomic evidence warrants caution. The original evidence for the proposed *LINC03112* ORF included extensive amino acid conservation across vertebrates and a predominance of nucleotide substitutions at third codon positions in monkeys. The proposed *LINC01278* ORF was originally selected for an excess of synonymous substitutions across 17 primate species (Anthropic 2026). Our evolutionary conservation analyses therefore do not constitute independent confirmation of their coding potential. Further experimental evidence is needed to establish the proposed peptides and their biological functions.

## Conclusions

Authentic TSSs and splice donors had higher predicted regulatory sensitivity than sites balanced for measured sequence composition and conservation. The CAGE and PRO-cap associations at TSSs and the CAGE association at splice donors persisted after additional adjustment for selected predicted reference activity characteristics. Predicted regulatory sensitivity and evolutionary conservation provided complementary information on regulatory architecture and coding-frame organization. Their combined analysis helped characterize the functional properties of candidate ORFs and identify priorities for experimental validation. The complementary information provided by AlphaGenome molecular sensitivity profiling and evolutionary conservation may inform the discovery of new genes in the human genome.

## Acknowledgments

The analyses reported here use conventional statistical methods without training machine learning models on AlphaGenome outputs. ChatGPT (OpenAI) was used as a coding assistant. The authors were responsible for the analytical design, code verification, and interpretation of results.

## Data availability

The analyses used public human reference sequences and transcript annotations (GRCh38 and Ensembl release 112) and precomputed variant scores from the AlphaGenome Atlas. Predicted reference CAGE and PRO-cap activity was obtained using the AlphaGenome application programming interface (API). Activity-adjustment results and candidate feasibility diagnostics are designated Supplementary Tables S18 and S19. Reference and expanded dataset manifests, statistical results, and candidate ORF summaries are provided in Supplementary Tables S1-S17.

