## Supplementary Materials for "AlphaGenome-Predicted Molecular Sensitivity Characterizes Human Gene Architecture Beyond Sequence Composition and Evolutionary Conservation"

**Supplementary Methods**

**Study design and reference gene selection**

In accordance with the AlphaGenome terms of use, no machine learning models were trained using AlphaGenome outputs. We analyzed two nonoverlapping cohorts of 100 annotated protein-coding genes each for discovery and replication. We used these genes as reference populations for the analysis of two proposed protein-coding open reading frames (ORFs) from Claude Conjectures (Figure 1). Human reference sequences and transcript annotations were obtained from the GRCh38 primary assembly and Ensembl release 112 (Schneider et al., 2017; Harrison et al., 2024).

The discovery cohort was selected from compact protein-coding genes of 2-5 kb with Ensembl canonical protein-coding transcripts containing three to eight exons. Regions extended 1 kb beyond each annotated gene boundary were screened to exclude overlap with any other annotated gene. We selected 100 eligible isolated genes, representing all 21 eligible autosomes, with 50 genes on each strand (random seed 20261224). An additional 100 compact protein-coding genes were used for replication. The expanded dataset comprised 498 additional protein-coding genes and 100 regions in each of five other categories: lncRNA, pseudogene, enhancer-containing, random intergenic, and GC-matched intergenic regions. The 498 additional genes included 259 genes outside the original homology components containing the reference cohorts. All 698 coding genes had Ensembl canonical protein-coding transcripts with three to eight exons. The expanded cohort comprised remaining compact isolated genes and longer isolated genes ranging from 2,131 to 10,000 bp in length. As in the reference cohorts, isolation was assessed over the gene and its 1-kb flanks. Reference gene characteristics, cohort membership, and genomic intervals are provided in Supplementary Tables S1 and S17.

Random and GC-matched intergenic regions were selected on the same chromosome and with the same extended region length as each discovery gene (random seed 20261225). Candidate regions contained only unambiguous bases, did not overlap previously selected regions and had no annotated gene within the region or its additional 1-kb buffer. The first eligible random region was retained. For GC matching, the region with the smallest absolute GC difference among 50 eligible random candidates was retained. For pseudogenes and lncRNAs (including lncRNA, lincRNA, antisense, processed transcript, sense intronic or sense overlapping biotypes), eligible annotated genes were 2-5 kb long, isolated from other gene annotations over their 1-kb extended intervals and free of ambiguous bases. One region per discovery gene was selected without replacement by minimizing the sum of the absolute log ratio of extended region lengths, four times the absolute GC-fraction difference, and a penalty of 0.25 for chromosome mismatch. The selected control regions were nonoverlapping. Enhancer-containing regions were centered on distal enhancer-like signatures (dELS) from the ENCODE GRCh38 candidate cis-regulatory elements version 3 BED file (ENCODE Project Consortium, 2020). Each was matched to a discovery gene by chromosome and extended region length. Up to 100 eligible elements were evaluated in randomized order (seed 20261225), and the region with the smallest absolute GC-fraction difference was retained.

**Variant enumeration and molecular sensitivity**

We enumerated all three possible single-nucleotide substitutions at each unambiguous reference nucleotide within the extended regions. Reference sequences were extracted using SAMtools (Danecek et al., 2021) or indexed FASTA access. Precomputed features were retrieved from the AlphaGenome Atlas through the AlphaGenome Python interface (Cheng et al., 2026), using the AVI_SCORE, AVI_SCORE_MODEL_FEATURES and AVI_SCORE_FEATURE_IMPORTANCE scorers. The primary analyses used seven molecular features: MAX_ABS_ATAC, MAX_ABS_DNASE, MAX_ABS_CONTACT_MAPS, MAX_ABS_CHIP_TF, MAX_ABS_CHIP_HISTONE, MAX_ABS_CAGE and MAX_ABS_PROCAP (Supplementary Table S2). These features represent predicted effects on chromatin accessibility (ATAC-seq and DNase-seq; Buenrostro et al., 2013; Thurman et al., 2012), chromatin contacts (Hi-C and Micro-C; Lieberman-Aiden et al., 2009; Hsieh et al., 2015), transcription factor binding and histone modifications (ChIP-seq; Johnson et al., 2007; Barski et al., 2007), and transcription initiation (CAGE and PRO-cap; Shiraki et al., 2003; Mahat et al., 2016).

Explicit splicing and protein-consequence predictors were excluded to avoid incorporating prior information about splice sites and coding consequences into the molecular sensitivity analysis. CACTUS 241-way conservation (phyloP scores from the Zoonomia Cactus alignment; Pollard et al., 2010; Sullivan et al., 2023) and PhastCons 470-way conservation probabilities from a vertebrate alignment (Siepel et al., 2005; Cheng et al., 2026) were examined separately from the regulatory molecular tracks. Molecular sensitivity at each nucleotide was the arithmetic mean of the three alternative-allele scores for each track. Representative gene profiles included the overall AVI score, seven molecular tracks and two conservation tracks, with a centered 21-bp rolling mean and annotated exon and coding sequence intervals (Supplementary Figure S1).

**Genomic landmarks and functional compartments**

We obtained landmark positions from transcript annotations using 1-based inclusive genomic coordinates. Splice donor and acceptor coordinates were the last nucleotide of the upstream exon and first nucleotide of the downstream exon, respectively. Translation start and stop landmarks were the first nucleotide of the corresponding annotated codon in transcriptional orientation. Transcript-oriented compartments comprised distal and proximal upstream intervals (-1,000 to -501 bp and -500 to -1 bp relative to the transcription start site (TSS)), 5′ untranslated region (UTR), coding sequence (CDS), introns, 3′ UTR, and proximal and distal downstream intervals (+1 to +500 bp and +501 to +1,000 bp relative to the transcription end site (TES)). Compartment contrasts used gene-level differences in mean within-region fractional ranks. The primary analysis excluded positions within 10 bp of transcript, splice and translation boundaries. We also examined alternative exclusion distances. Five contrasts were defined as the first compartment minus the second: proximal versus distal upstream (C1), CDS versus intron (C2), 5′ UTR versus CDS (C3), 3′ UTR versus CDS (C4), and proximal versus distal downstream (C5). The primary contrast required at least 20 scored nucleotides and 80% score coverage in each compartment. Reference sensitivity analyses used no exclusion, 25-bp exclusion, and a 50-nucleotide minimum. The initial statistical tests used 20,000 cluster bootstrap replicates and 100,000 two-sided cluster sign flips, with Holm correction within the 35 molecular and 10 conservation compartment comparisons separately by cohort or expanded population.

**Spatial autocorrelation and overlap**

For each of the 200 genes, nucleotide-level molecular scores were ranked and standardized within the region. Spatial autocorrelation at 25, 100 and 500 bp was the mean product of standardized ranks for nucleotide pairs separated by the respective distance. For comparison, we averaged the corresponding products across 100 random permutations of nucleotide order (seed 20261225). We used the same calculation for CACTUS, excluding pairs with missing scores. Gene-level estimates were summarized by their medians (Supplementary Figure S6).

High-sensitivity positions in each track had scores at or above the within-region 90th percentile. For each of 21 track pairs, observed overlap was the fraction of positions high in both tracks. Expected overlap was calculated as the product of the two high-score fractions. The enrichment ratio was the observed overlap divided by the expected overlap. Observed overlap, expected overlap and enrichment ratios were summarized separately by their medians across genes (Supplementary Figure S7).

**Landmark-aligned profiles and circular-shift enrichment**

For each gene and track, we converted nucleotide scores to fractional ranks, (rank - 0.5)/N, where N was the number of finite scores. Profiles spanning ±500 bp of TSSs, TESs, splice donors and splice acceptors were aligned in transcriptional orientation. Profiles were averaged across landmarks of the same type within each gene and then across genes within each cohort. Pearson correlations were calculated between the mean profiles of the discovery and replication cohorts (Supplementary Table S7).

Local enrichment was the observed mean fractional rank within ±10 bp of each landmark minus the expected mean rank across all circular shifts of the profile. Circular shifts preserve the spatial arrangement within each profile and the spacing among landmarks (Gel et al., 2016).

We summarized gene-level enrichment for each cohort (Supplementary Table S6). Separate analyses accounted for clustering by chromosome and by connected homology groups from the expanded dataset. For each grouping, 20,000 cluster bootstrap samples (Field and Welsh, 2007) yielded gene-weighted percentile 95% confidence intervals. One-sided sign-flip tests (100,000 permutations, seed 20261225) assessed positive mean enrichment, assigning a common sign within each cluster. The larger of the chromosome- and homology-based P values was retained. Holm correction (Holm, 1979) was applied separately within each cohort to the 14 primary comparisons (seven molecular tracks at TSSs and splice donors). TES, splice acceptor and conservation comparisons were secondary.

We also examined six types of landmarks for central enrichment (F1), five paired differences between landmark enrichments (F2), local contrasts at isolated translation boundaries (F3), and near-minus-far translation-boundary contrasts (F4). We classified translation boundaries by distance to the nearest annotated regulatory landmark: ≤50 bp (near) or >50 bp (far). The local contrast was the mean rank at offsets -10 to +10 minus the average of the means at offsets -100 to -26 and +26 to +100. For these four families, Holm correction was applied separately to molecular and conservation tracks across six, five, two and two landmark endpoints, respectively. Two-sided sign-flip tests accounted for chromosome and homology clustering separately, with the larger P value retained.

**Sequence- and conservation-balanced landmark comparisons**

We compared authentic TSSs and canonical GT splice donors with control positions in the same gene region. TSS controls were 50-500 bp from the annotated TSS in either direction; donor controls were unused strand-oriented GT dinucleotides within the canonical transcript body, centered at the preceding nucleotide. Eligible controls had complete ±100-bp covariate windows and were more than 20 bp from known transcript, splice and translation landmarks, including those of alternative annotated transcripts of the same gene. The primary B2 design matched the oriented reference nucleotide exactly. Both cases and controls required at least 90% CACTUS score coverage in each conservation window. Absolute differences in GC fractions within ±25 and ±100 bp were limited to 0.12 and 0.10, respectively, and the CpG observed-to-expected ratio within ±100 bp differed by no more than 0.60. Mean CACTUS scores within ±10 and ±100 bp were matched within one discovery-based scale unit for each window. Scales were derived separately by landmark type from the standard deviations of discovery cases, with floors of 0.05 for conservation means, 0.01 for dinucleotide frequencies, 0.10 for CpG observed-to-expected ratio and 0.02 for other covariates. Cases without eligible controls were excluded.

The B2 balancing procedure used 39 covariates: GC fractions at two radii, CpG observed-to-expected ratio, 32 oriented dinucleotide frequencies (16 at each of ±25 and ±100 bp), two CACTUS means and two conservation-score availability fractions. We used two-stage linear programming (SciPy HiGHS) separately for each cohort or expanded population and landmark. We first minimized the maximum absolute standardized mean difference (SMD), then minimized the weighted matching distance subject to an SMD tolerance of 0.10 or, if greater, the best feasible imbalance plus 10⁻⁶. SMD denominators were fixed to the square root of the average of case and pre-optimization control variances, using equal gene weights and equal eligible-control weights within each case before optimization. Matching distance was the square root of the average of three block-specific mean squared standardized differences (GC/CpG, dinucleotide frequencies, and conservation means). Conditional control weights summed to one for each case and were capped at 0.75 when at least two eligible controls existed; single-control cases were retained. No minimum effective sample size was imposed. Effective sample sizes were reported for individual cases and pooled unique control positions after accounting for reuse. Alternative designs restricted TSS controls to upstream sites, donor controls to intronic or exonic sites, or capped weights at 1/3 for pools of at least three controls and 1/2 for two controls. We also checked whether control sites were within 20 bp of landmarks of other genes. For the expanded analyses, we used the matching scales from the discovery cohort. We determined the weights without using molecular outcomes.

The primary outcome was the mean fractional rank within ±10 bp of the authentic landmark minus the weighted mean at its controls. Alternative radii were 0, 5 and 25 bp; the local contrast used the same central-minus-flank definition as F3. Each window required at least 80% score coverage. We excluded a matched comparison if the outcome was missing at the authentic landmark or at any control with a positive weight. The control weights were not renormalized. Differences were averaged across retained landmarks within each gene and then across genes. Holm correction covered 14 primary molecular comparisons (two landmarks × seven tracks) within each cohort. Statistical inference was conditional on the eligible matched population and the fixed control weights.

**Adjustment for predicted reference molecular activity**

Predicted reference activity refers to the molecular output for the unmodified reference DNA sequence; molecular sensitivity was derived from the three alternative alleles. CAGE and PRO-cap predictions were obtained separately for the 200 reference genes using the AlphaGenome API (ALL_FOLDS model setting, 1-Mb input context, no ontology restriction). Predictions were retained at 1-bp resolution over each original analysis region with an additional 2-kb margin on each side. All 546 CAGE and 12 PRO-cap tracks were retained in genomic-forward coordinates. We could not establish whether the API and Atlas variant scores used the same model checkpoint and normalization.

For CAGE and PRO-cap separately, we summarized activity in centered 21-, 101- and 501-bp windows. Within each window, the mean activity per track was calculated; the mean, maximum, median and 90th percentile across tracks were calculated for all tracks, sense tracks and antisense tracks separately. Spatial asymmetry was calculated as the difference between log(1 + downstream mean activity) and log(1 + upstream mean activity), in transcriptional orientation, for each track group and window. Each molecular feature had 45 activity summaries. Nonnegative activity summaries were transformed by log(1 + activity) before balancing; signed asymmetry was retained without further transformation.

We examined activity adjustment for three associations identified in the initial matched-landmark analysis: TSS/CAGE, TSS/PRO-cap and splice donor/CAGE. The original B2 eligible control pools and 39 sequence and conservation covariates were retained. The CORE3 design added the 501-bp maximum across all tracks and the 501-bp means across sense and antisense tracks. FULL8 additionally included the 501-bp median and 90th percentile across all tracks, the 21-bp maximum and 101-bp mean across all tracks, and 501-bp sense-track asymmetry. For each design, we examined the full B2 population and the subset of authentic landmarks for which every selected activity value fell within its corresponding range among eligible controls (SUPPORT). Marginal support did not require that one control satisfy all ranges simultaneously. Optimization required at least eight genes.

We repeated the two-stage balancing procedure for each cohort and association. The activity-adjusted matching distance added an activity block to the three original blocks, using discovery-based standard deviations with a floor of 0.01 for activity covariates. We selected designs with adequate mean balance (maximum absolute SMD ≤0.10) in both cohorts before examining molecular sensitivity. We used CORE3 for all three associations and FULL8_SUPPORT for splice donor/CAGE. Baseline and activity-adjusted weights were estimated separately for the same retained landmarks and eligible control pools. Gene weights, conditional control-weight bounds and the primary ±10-bp sensitivity-rank outcome were unchanged. The difference between the adjusted and baseline gene-level effects was also calculated. We also examined weighted SMDs using pooled standard deviations for all 45 activity summaries, weighted Kolmogorov-Smirnov distances, quantiles and absolute activity differences within matched landmarks.

We used the chromosome-homology calibration described below, with 20,000 simulations per scenario and both H0 and H1 groupings. The larger calibrated variance-sum P value across the two homology definitions was retained. Holm correction covered four designs within each cohort, separately for baseline, activity-adjusted and paired-change contrasts. We also applied a conservative Holm correction based on 14 tests. Confidence intervals were the envelope of the two variance-sum t-based intervals, not simulation-calibrated intervals. Exploratory equivalence tests of the paired changes used absolute rank-difference margins of 0.01, 0.02 and 0.05, with Holm correction within each cohort and margin. Activity adjustment was performed for the 200 reference genes only and did not include contact-map sensitivity or the expanded populations.

**Coding-position differentiation and sequence standardization**

We reconstructed annotated CDSs in transcriptional orientation across exon junctions. Reading frames were checked for initiation and termination codons, internal stops, complete codons and consistency with CDS phase. Initiation and termination codons were removed. The primary coding-position contrast was the mean of the first- and second-position fractional ranks minus the mean third-position rank. Complete codons were excluded if any constituent nucleotide lay within 10 bp of an annotated landmark; at least 20 eligible codons were required. Boundary exclusions of 0, 25 and 50 bp were also examined. Reference-base and trinucleotide standardization used strata containing at least three observations at each codon position. Within-stratum contrasts were weighted by the minimum of the three position-specific counts, with a minimum summed stratum weight of 20. Trinucleotides were defined in contiguous genomic sequence in transcriptional orientation. A separate analysis compared nondegenerate and fourfold-degenerate third positions after reference-base standardization. Genes were the units of statistical inference. Molecular and conservation tracks constituted separate testing families. Equivalence of the molecular coding-position contrasts was examined using absolute rank-difference margins of 0.01, 0.02 and 0.05. On the fractional-rank scale, margins of 0.01, 0.02 and 0.05 correspond to differences of one, two and five percentile-rank points. We used 0.02 as the primary analytical margin and the narrower and wider margins for sensitivity analyses. The margins have no experimentally established biological interpretation.

**Expanded confirmation and genomic-region specificity**

We examined the compartment, landmark and coding-position findings in the 498 additional coding genes and in the subset outside the original reference homology components. We selected associations with concordant directions and statistical significance in both reference cohorts across the original clustering specifications. Confirmation required concordant direction and Holm-adjusted P < 0.05 under the original expanded-population inference; this population was not assumed to be independent of AlphaGenome development data. Regional comparisons examined absolute score magnitude, spatial autocorrelation and cross-track colocalization across the coding and five other genomic categories. Sequence balance was assessed using GC content, repeat content, mono- and dinucleotide frequencies, and CpG observed-to-expected ratio. We used linear programming to determine bounded control weights without reference to the molecular outcomes. The maximum absolute SMD had to be 0.10 or less. Statistical inference for these secondary comparisons used fixed weights.

**Homology, statistical calibration and repeat sensitivity**

Sequence similarity was assessed with BLASTN (Camacho et al., 2009), using the original connected-component definition (H0; ≥70% identity, ≥500 bp aligned length, E-value threshold 10⁻¹⁰). A repeat-masked definition (H1) required at least 500 paired unmasked bases and ≥70% identity. Two additional definitions required reciprocal coverage of at least 25% or 50%. The initial analyses accounted for chromosome and homology clustering separately using gene-level effects. For the primary matched-landmark and coding-position comparisons, we accounted for both sources of clustering using the sum of chromosome and homology cluster variance components minus the intersection component (two-way), and the sum without subtraction (variance-sum). Components used centered gene-level effects, cluster-summed residuals and the finite-cluster factor G/(G - 1), divided by the squared gene count. Nominal t inference used the smaller cluster count minus one as degrees of freedom. Repetitive sequences were identified using the UCSC Genome Browser RepeatMasker annotation for GRCh38 (hg38 rmsk table). Repeat content was calculated as the proportion of each region covered by RepeatMasker annotations. Repetitive sequences were masked before sequence comparison. The analysis scripts did not record the database release used for the archived repeat intersections. The two-way variance formula follows the inclusion-exclusion principle for multiway clustering (Cameron et al., 2011).

Calibration used 20,000 simulated gene-level datasets per endpoint and dependency scenario, retaining the observed chromosome and homology memberships. Independent residuals and independent chromosome- and homology-level random effects were combined with variance fractions (chromosome, homology) of (0,0), (0.2,0), (0,0.2), (0.1,0.1), (0.2,0.2) and (0.4,0.4). For each variance estimator, empirical two-sided tail probabilities were calculated from simulated studentized null statistics using the plus-one correction (Phipson and Smyth, 2010); nonfinite simulated statistics counted against rejection. The maximum empirical P value across scenarios was retained. Equivalence was evaluated by two one-sided tests at each margin, taking the larger P value and then the maximum across scenarios. Holm correction was applied within the original primary matched-landmark and track-specific coding families. Calibration applies to the simulated dependency structures. We repeated the calibration under both H0 and H1 after restricting genes to regional repeat fractions ≤50% or ≤25%. Individual nucleotides overlapping repeats were retained. We recalculated effects after omitting each cluster in turn to assess its influence. The expanded matched-landmark gene-level effects were not included in the crossed-dependency calibration.

**Candidate ORF identification and sequence verification**

We examined two short ORFs proposed by Claude Conjectures: *LINC03112* (42 amino acids) and *LINC01278* (89 amino acids). Annotated chromosome X transcript sequences were reconstructed from Ensembl exons in negative-strand transcriptional order. We identified ATG-initiated ORFs of the proposed protein length. The proposed contiguous genomic ORFs were verified against the reference sequence for initiation, termination, absence of internal stops and predicted protein length. The analyzed intervals were chrX:2,584,026-2,584,154 and chrX:63,428,651-63,428,920, respectively (GRCh38, 1-based inclusive, negative strand). Both included the termination codon. The *LINC01278* ORF was present in seven of 40 examined annotated isoforms; the *LINC03112* ORF was absent from all nine examined annotated chromosome X isoforms. Coordinates and sequences are provided in Supplementary Table S8.

**Candidate molecular and evolutionary characterization**

Each ORF was extended by 1 kb on both sides, yielding 2,129 bp for *LINC03112* and 2,270 bp for *LINC01278*. We retrieved scores for all 6,387 and 6,810 substitutions, respectively, using the same procedure as for the reference genes. Nucleotide-level means and within-region fractional ranks were calculated for the seven molecular tracks and CACTUS conservation. The mean rank within each ORF, including its initiation and termination codons, was compared with the mean rank in the pooled flanks. Raw mean scores were also calculated. We summarized the number of molecular tracks with positive rank differences and the unweighted mean rank difference across tracks (Supplementary Table S10).

We constructed reference distributions for translation boundaries using the annotated start and stop codons of the 200 reference genes. Codons with exactly three annotated nucleotides and complete genomic coverage of the ±1-kb neighborhood were retained. Within each 2,001-bp window, nucleotide scores were converted to fractional ranks and averaged over the central 21 bp. The same procedure was applied to each candidate codon, using the first nucleotide in transcriptional orientation as the center. Empirical percentiles were calculated separately against each cohort as 100 times the fraction of reference scores below the candidate plus half the fraction equal to it. Molecular percentiles were averaged across seven tracks without weighting; conservation was summarized separately (Supplementary Table S9). Because these are short ORFs, the start- and stop-codon windows overlapped substantially for each candidate. We used the percentiles for descriptive comparisons.

**Coding-consequence analysis**

We assigned coding consequences to all substitutions within the candidate ORFs from their proposed reading frames, without using Atlas protein-consequence annotations. Coding consequences were determined using the standard genetic code in the transcriptional orientation. All nine substitutions in the initial codon were classified as initiation codon variants. Terminal codon substitutions were classified as stop-retained or stop-lost. Internal substitutions were classified as synonymous, missense or stop-gained. Mean CACTUS, PhastCons and seven molecular feature scores were calculated separately by consequence category, omitting missing scores. Differences between missense and synonymous means were calculated for each candidate (Supplementary Tables S11 and S12). We report these comparisons descriptively, without adjustment for codon position, substitution composition or dependence among alternative alleles at the same nucleotide.

Reference distributions for length-matched sequences and ORFs

Internal candidate ORF segments excluded the initiation and termination codons (123 bp for *LINC03112* and 264 bp for *LINC01278*). Nucleotide-level mean ranks and coding-position contrasts were evaluated for both conservation measures and the seven molecular tracks. Length-matched reference windows were drawn from annotated coding sequences and from the five noncoding-category populations. We also scanned noncoding regions for ATG-initiated uninterrupted reading frames of the same peptide length to account for selection of sequences containing ORFs. Control populations included exact-length ORFs, ORFs within 0.05 GC fraction of the candidate, and ORFs satisfying that GC criterion and a dinucleotide total variation distance ≤0.15. Length-matched windows and same-length ORFs not overlapping the target ORF within the candidate regions were evaluated separately. Comparisons with few controls were descriptive. The percentiles do not estimate probabilities of coding function (Supplementary Table S15). For annotated coding genes, windows advanced by one codon through the spliced reading frame; separate reference populations required contiguous genomic sequence and, additionally, GC fraction within 0.05 of the candidate. In noncoding-category regions, length-matched windows advanced by one nucleotide and coding-position contrasts included both artificial triplet orientations. Same-length ATG-initiated ORFs were identified on both strands. Local length-matched windows advanced by three nucleotides in each orientation and excluded overlap with the target ORF, but could overlap one another. Mean scores and coding-position contrasts required at least 80% nucleotide and complete-codon score coverage, respectively. Within each reference region, the candidate percentile was the fraction of eligible windows below the observed candidate value plus half the fraction tied. We averaged percentiles with equal weight per region, excluding regions without eligible finite outcomes. Alternative H0 and H1 summaries averaged percentiles within homology components and then equally across components. Overlapping windows and related regions are not independent observations.

**Reference activity assessment of candidate ORFs**

CAGE and PRO-cap reference activity was retrieved and summarized for both candidate regions using the same model setting, context, margin and track definitions as the reference genes. Local control windows matched the internal ORF length, advanced by three nucleotides and excluded overlap with the complete candidate ORF. We examined the transcriptional orientation of each candidate only. Sequence-restricted controls required a GC-fraction difference ≤0.05 and dinucleotide total variation distance ≤0.15. We also searched the same local region for uninterrupted ORFs of equal length in the candidate orientation. For sequence-restricted controls, we attempted to balance GC fraction, 16 dinucleotide frequencies, mean CACTUS and PhastCons scores, and the CORE3 or FULL8 activity covariates using two-stage linear programming with control-pool standard deviations, a maximum weight of 0.25 per window and a maximum absolute standardized difference target of 0.10. We fixed the matching weights before examining molecular sensitivity. Where balance could not be achieved, we report unweighted local contrasts and empirical percentiles only. Overlapping windows were not treated as independent observations; spatial weight concentration was assessed by distributing each window weight equally across its constituent nucleotides. No population-level significance tests were performed.

**Software and statistical inference**

Analyses were performed using Python (3.9-3.12), NumPy (Harris et al., 2020), pandas (McKinney, 2010), SciPy (Virtanen et al., 2020), Matplotlib (Hunter, 2007), SAMtools (Danecek et al., 2021), BLAST+ (Camacho et al., 2009), and the AlphaGenome Python interface. We aggregated scores at the gene level for statistical inference to account for dependence among substitutions, adjacent nucleotides and molecular tracks. The primary matched comparisons and coding-position sensitivity analyses used the calibrated two-sided and equivalence procedures described above, with Holm-adjusted P < 0.05. For the other comparisons, we used the original cluster-based tests specified above. Only public reference sequences, annotations and computational scores were analyzed; no participant-level genomic or clinical data were used.

**Supplementary Results**

**Reference gene cohorts and molecular features**

The discovery and replication cohorts comprised 100 annotated protein-coding genes each, with 1,663,881 and 1,675,443 enumerated substitutions, respectively (Figure 1). Median gene lengths were 3,379.5 and 3,618.0 bp, and the median number of exons was four in both cohorts. Mean regional GC content was 51.85% and 53.49%, respectively (Table 1; Supplementary Table S1). Atlas scorer metadata and molecular features are listed in Supplementary Table S2. Representative profiles for *COMTD1*, *SPMIP10* and *VPS37D* show the variation in molecular sensitivity within individual gene regions (Supplementary Figure S1). The full dataset comprised 698 protein-coding genes and 500 other regions, covering 8,249,115 nucleotides and 24,747,345 substitutions.

**Spatial organization of molecular sensitivity**

At a genomic separation of 25 bp, median molecular autocorrelation ranged from 0.423 to 0.684 across the seven tracks, compared with 0.112 for CACTUS conservation. At 100 bp, the molecular coefficients ranged from 0.165 to 0.515, whereas conservation autocorrelation was 0.054. Molecular autocorrelation was much lower at 500 bp (Supplementary Figure S6). Median observed-to-expected overlap ratios for the highest-scoring deciles ranged from approximately 4.30 to 7.29 across the 21 track pairs, with the strongest overlap between ATAC and DNase (Supplementary Figure S7).

**Functional compartment differentiation**

Molecular sensitivity differed across annotated functional compartments after excluding positions within 10 bp of landmarks (Figure 2). In the full expanded population, proximal upstream intervals had higher CAGE and PRO-cap ranks than distal upstream intervals (mean differences 0.176 and 0.157; 498 genes). CDS ranks exceeded intron ranks for CAGE (0.151) and chromatin contacts (0.109), as well as CACTUS (0.241) and PhastCons (0.255). The 5′ UTR showed higher CAGE (0.180) and PRO-cap (0.239) sensitivity than the CDS, but lower CACTUS (-0.183) and PhastCons (-0.192) conservation. The 3′ UTR had lower CAGE sensitivity (-0.093) and conservation (CACTUS -0.183; PhastCons -0.199) than the CDS.

**Molecular sensitivity around annotated landmarks**

Strand-oriented profiles showed distinct spatial patterns around TSSs, splice donors, splice acceptors and TESs (Supplementary Figures S2-S5). Across the seven molecular tracks, correlations between discovery and replication mean profiles ranged from 0.916 to 0.947 for TSSs and from 0.819 to 0.972 for splice donors (Supplementary Table S7). Molecular sensitivity was markedly enriched near TSSs in the circular-shift comparisons (Figure 3A). Mean CAGE rank enrichment was 0.354 in each cohort, and PRO-cap enrichment was 0.306 and 0.302 in discovery and replication, respectively. Chromatin contact enrichment was 0.257 and 0.270, and histone modification enrichment was 0.227 and 0.234. All seven molecular tracks showed significant TSS enrichment in both cohorts after Holm correction, with either chromosome or homology clustering. At splice donors, mean CAGE enrichment was 0.223 in discovery and 0.182 in replication, while chromatin contact enrichment was 0.185 and 0.164 (Figure 3B). Four tracks (CAGE, PRO-cap, chromatin contacts and histone modifications) exhibited significant enrichment in both cohorts. ATAC and transcription factor binding were significant in discovery only; DNase was not significant in either cohort (Supplementary Table S6).

**Matched regulatory landmarks and statistical calibration**

Authentic splice donors showed greater predicted CAGE and chromatin contact sensitivity than sequence- and conservation-balanced unused GT sites. At ±10 bp, gene-level mean CAGE differences were 0.15145 in discovery and 0.14627 in replication; corresponding chromatin contact differences were 0.13091 and 0.13492. TSS differences were 0.11433 and 0.14172 for CAGE, and 0.09292 and 0.11596 for PRO-cap. These four associations remained significant in both cohorts after Holm correction across the 14 primary tests, under both scenario-calibrated variance estimators, both homology definitions and all three repeat-content specifications (Figure 4; Supplementary Figure S9; Supplementary Tables S3 and S13). Under H1 and a ≤25% repeat restriction, the adjusted variance-sum P values ranged from 0.00070 to 0.01870. Under the ≤25% repeat-content restriction, 61 discovery genes contributed to the donor contrasts and 66 to TSS contrasts; 70 replication genes contributed to each. Local donor contrasts also remained positive for CAGE and chromatin contacts, consistent with localized enrichment. After balancing, the maximum absolute SMD was approximately 0.10 for B2 in each reference cohort and both expanded populations (Supplementary Table S3). Both expanded populations confirmed all four associations using the original cluster-based tests.

Calibration covered 630 combinations of endpoints and homology definitions. Nominal two-way inference showed median type I error rates of 6.58%-8.60% across the simulated dependency scenarios (nominal 5%), with individual endpoint rates reaching 30.85%. Median error rates for variance-sum inference were below 5% (0.66%-4.74%), but some individual endpoints had inflated rates. We therefore used empirical P values from the simulations for the primary comparisons. The calibration under repeat-content restrictions included 256 additional analyses (Supplementary Figure S10; Supplementary Table S16).

**Molecular sensitivity after adjustment for predicted reference activity**

Reference activity profiles were obtained for 1,113,108 nucleotides in the 200 reference genes. After sequence and conservation balancing alone, the maximum activity SMD across the eight FULL8 covariates was 1.751 and 1.989 for TSS/CAGE, 0.704 and 0.980 for TSS/PRO-cap, and 0.272 and 0.080 for donor/CAGE in discovery and replication, respectively. Only 3.1% and 5.1% of TSS/CAGE landmarks fell within all eight marginal control ranges. The corresponding proportions were 16.3% and 12.2% for TSS/PRO-cap, and the gene-weighted proportions were 21.7% and 25.9% for donor/CAGE. CORE3 balanced all selected sequence, conservation and activity covariates in both cohorts without excluding additional B2 landmarks (98 genes per cohort for each TSS endpoint and 95 and 99 genes for donor/CAGE). FULL8 achieved balance in both cohorts only for the support-restricted donor comparison, which included 57 landmarks in 41 discovery genes and 78 landmarks in 49 replication genes.

After CORE3 adjustment, the mean TSS/CAGE rank differences were 0.11082 and 0.13189 in discovery and replication, compared with 0.11433 and 0.14172 before activity adjustment. The adjusted TSS/PRO-cap differences were 0.09369 and 0.10988, compared with 0.09292 and 0.11596. The adjusted donor/CAGE differences were 0.13520 and 0.14286, compared with 0.15145 and 0.14627. In the support-restricted donor comparison, adjustment for all eight activity summaries yielded differences of 0.22738 and 0.18799, compared with 0.21219 and 0.18818 on the same retained populations. All four comparisons remained significant in both cohorts after the conservative 14-test Holm correction (adjusted P = 0.00070-0.02035; Figure 7; Supplementary Table S18). All adjusted effects remained positive when individual chromosomes or homology groups were omitted in turn.

None of the changes in effect estimates after activity adjustment was significant after Holm correction. Exploratory equivalence within ±0.05 was established in all eight cohort-specific comparisons, within ±0.02 in two, and within ±0.01 in none. Across all 45 activity summaries, the maximum absolute SMD after adjustment was still 1.682 and 1.931 for TSS/CAGE, 0.826 and 1.074 for TSS/PRO-cap, and 0.467 and 0.354 for CORE3 donor/CAGE. For the FULL8_SUPPORT donor comparison, the corresponding values were 0.275 and 0.476; the maximum weighted Kolmogorov-Smirnov distances among the eight selected covariates were 0.343 and 0.361. The associations persisted after balancing selected activity means; activity balance remained incomplete.

**Regulatory molecular sensitivity and evolutionary coding-position differentiation**

After trinucleotide standardization and 10-bp boundary exclusion, maximum absolute regulatory contrasts were 0.00536 in discovery, 0.00649 in replication, 0.00316 in the expanded cohort and 0.00381 in the expanded population without reference homology (Figure 5). All seven tracks satisfied equivalence within ±0.02 in each population under H1 calibrated variance-sum inference. Equivalence within ±0.01 was established for all seven tracks in the two expanded populations, but not in the smaller reference cohorts. Under a ≤25% repeat restriction, all seven tracks remained equivalent within ±0.02 in all four populations under H0 and H1. At ±0.01, equivalence persisted for all seven tracks in the full expanded population and four tracks in the expanded population without reference homology (Supplementary Figure S11). In contrast, both evolutionary conservation measures retained significant positive trinucleotide-standardized coding-position contrasts in every population under both homology definitions and the ≤25% repeat restriction, with effects ranging from 0.11811 to 0.30719 (Supplementary Tables S4 and S13). The minimum eligible gene counts across the seven molecular tracks were 52, 67, 359 and 192 in discovery, replication, full expansion and expansion without reference homology, respectively; under the ≤25% repeat restriction these fell to 41, 48, 187 and 144. These equivalence results apply to genes with sufficient eligible trinucleotide strata.

None of the molecular tracks showed a significant local contrast at isolated translation boundaries (>50 bp from the nearest regulatory landmark). In the full expanded population, the CAGE local contrasts were 0.00155 at isolated start codons (200 genes) and 0.00692 at isolated stop codons (401 genes), with adjusted P = 1.00 for both. The near-minus-far CAGE contrasts were 0.07393 and 0.09739 at start and stop codons (497 and 498 genes; adjusted P = 0.00070 for each), respectively. Corresponding contrasts in the expanded population without reference homology were 0.07321 and 0.08054 (adjusted P = 0.00070 and 0.02160). At isolated start codons, CACTUS and PhastCons showed significant positive local contrasts (0.083 and 0.085, respectively). PhastCons also showed significant enrichment at isolated stop codons (0.021). CAGE sensitivity near translation boundaries was associated with proximity to regulatory landmarks (Supplementary Table S5).

**Expanded confirmation of selected endpoints**

Both the full expanded population and the 259-gene subset outside the original reference homology components confirmed 77 of 78 selected reference endpoints: 15/15 molecular and 6/6 conservation compartment contrasts, 17/17 molecular and 9/9 conservation landmark enrichments, 12/12 molecular and 4/5 conservation paired landmark contrasts, 2/2 molecular proximity associations, 4/4 matched molecular landmark associations, and 8/8 coding-position conservation endpoints. The CACTUS donor-acceptor contrast was the only endpoint not confirmed. Supplementary Table S5 gives the original cohort-specific effects and confidence intervals. Crossed-dependency calibration was not performed for every endpoint.

**Regional specificity of molecular sensitivity**

Molecular tracks showed substantial colocalization even in random intergenic regions. Repeat masking reduced the number of BLAST alignments from 80,029 to 2,229 and the largest connected homology component from 453 to 24. In the weighted regional analyses, 244 of 264 main tests had acceptable sequence balance. Seven comparisons were significant under H1, but none remained significant under both H0 and H1. For example, the enhancer-GC-matched intergenic difference in the CAGE 90th percentile remained similar after balancing (0.0910 unweighted and 0.0875 weighted), but its Holm-adjusted P value was 0.01344 under H1 and 0.39050 under H0 (Supplementary Table S14). Evidence of differences between genomic categories was weaker than that for local landmarks.

**Contrasting molecular and evolutionary profiles of two candidate ORFs**

The proposed *LINC03112* and *LINC01278* ORFs contained 129 and 270 bp, including termination codons, encoding 42 and 89 amino acids, respectively. Both genomic reading frames contained ATG initiation codons and in-frame termination codons without internal stops. The proposed *LINC01278* ORF was present in seven of 40 examined transcript isoforms. The *LINC03112* ORF was absent from all nine examined chromosome X isoforms (Supplementary Table S8).

*LINC01278* had higher mean ranks within the ORF than in its flanks for five of seven molecular tracks (ATAC, DNase, histone modifications, CAGE and PRO-cap; Figure 6A). The largest differences were observed for CAGE (0.262), PRO-cap (0.218) and DNase (0.218). The mean molecular rank difference was 0.124, and the CACTUS conservation rank difference was 0.099 (Table 2). Positive rank differences did not always correspond to greater raw mean scores, reflecting differences in score distributions (Supplementary Table S10). *LINC03112* had lower mean ranks within the ORF than in its flanks for six of seven molecular tracks, with the largest reductions for DNase (-0.271), ATAC (-0.231) and transcription factor binding (-0.201). Chromatin contacts were the only feature with a positive rank difference (0.184). The mean molecular rank difference was -0.118. The conservation rank difference was 0.355, compared with 0.099 for *LINC01278* (Figure 6A; Table 2).

**Candidate translation boundaries relative to annotated coding genes**

Relative to the replication reference distributions, *LINC01278* had mean molecular percentiles of 52.1 at its proposed start codon and 88.4 at its stop codon. All seven molecular tracks reached at least the 80th percentile at the stop codon, including PRO-cap at the 95th percentile. Conservation percentiles were 62 and 29 at the start and stop codons, respectively. *LINC03112* had mean molecular percentiles of 13.3 and 19.0 at the corresponding boundaries, but conservation percentiles of 95 and 80 (Table 2; Supplementary Figure S8). Comparisons with both reference cohorts are presented in Supplementary Table S9.

**Evolutionary conservation by predicted coding consequence**

Of the 387 substitutions within the *LINC03112* ORF, 269 were missense and 89 synonymous under the proposed reading frame. The corresponding counts among 810 substitutions in *LINC01278* were 562 and 192. The remaining variants were initiation codon variants or stop-gained, stop-lost or stop-retained substitutions (Supplementary Table S11). For *LINC03112*, mean CACTUS scores were 2.713 for missense and 0.235 for synonymous substitutions, a difference of 2.478. Mean PhastCons scores were 0.982 and 0.764, respectively (difference 0.218). *LINC01278* exhibited smaller differences: mean CACTUS scores of 0.340 and 0.143 (difference 0.196), and mean PhastCons scores of 0.050 and 0.039 (difference 0.011; Figure 6B and Table 2). Regulatory molecular scores showed little differentiation between predicted missense and synonymous substitutions in *LINC01278*; in *LINC03112*, mean molecular scores were lower for missense substitutions across all seven tracks (Supplementary Table S12).

**Coding-position conservation in candidate ORFs**

After exclusion of the initiation and termination codons, *LINC03112* had mean CACTUS and PhastCons ranks of 0.82803 and 0.91881, compared with 0.58622 and 0.69276 for *LINC01278*. The CACTUS coding-position contrast was 0.25836 for *LINC03112* and 0.07711 for *LINC01278* (PhastCons contrasts 0.06656 and 0.02174). Relative to length-matched annotated coding segments, their CACTUS contrasts were at the 60.06th and 15.45th percentiles, respectively. Restriction to contiguous coding segments yielded percentiles of 59.61 and 20.92; further restriction to GC-matched contiguous segments yielded 60.53 and 29.04. Against length-matched lncRNA segments, the corresponding percentiles were 99.83 and 98.58; against pseudogene segments, 97.71 and 92.34. Among ORFs of the same length, *LINC03112* ranked at or above the 97th percentile in each of the five noncoding reference categories. The percentiles for *LINC01278* varied across categories: 77.27 against pseudogenes, 95.65 against lncRNAs and 97.62 against enhancers. Exact-length ORFs were found in 310 reference regions for *LINC03112* and 95 for *LINC01278*. Of these, 304 and 88 regions, respectively, contributed eligible CACTUS coding-position contrasts to Figure 6C. No controls met the strict GC and dinucleotide matching criteria for *LINC03112*, and only two did for *LINC01278*. Neither candidate had a same-length local ORF control. We did not draw statistical inferences from these comparisons (Figure 6C; Supplementary Table S15).

**Local reference activity comparisons of candidate ORFs**

None of the 585 local length-matched windows in the transcriptional orientation of *LINC03112* met the sequence-matching criteria. For *LINC01278*, 400 of 491 local windows met these criteria. For *LINC01278*, even the best balance of sequence and conservation covariates gave a maximum standardized difference of 4.100. Balanced activity-adjusted comparisons could not be obtained for either candidate. Compared with the 400 sequence-restricted windows, the *LINC01278* internal ORF had CAGE and PRO-cap sensitivity rank differences of 0.29846 and 0.24820 (empirical percentiles 98.0 and 90.0). Against the 585 length-matched windows, the *LINC03112* internal ORF had corresponding differences of -0.14692 and -0.07396 (percentiles 17.4 and 42.4). The candidates had different local control populations; these comparisons do not establish whether their contrasting sensitivity profiles are independent of reference activity (Supplementary Table S19).

**Supplementary Figures**

**Supplementary Figure S1** Molecular sensitivity profiles of *COMTD1*, *SPMIP10* and *VPS37D*.

**Supplementary Figure S2** Molecular sensitivity and conservation around transcription start sites. Mean within-region fractional ranks (0 to 1) are aligned in transcriptional orientation and averaged first within genes, then across genes.

**Supplementary Figure S3** Molecular sensitivity and conservation around splice donors. Mean within-region fractional ranks (0 to 1) are aligned in transcriptional orientation and averaged first within genes, then across genes.

**Supplementary Figure S4** Molecular sensitivity and conservation around splice acceptors. Mean within-region fractional ranks (0 to 1) are aligned in transcriptional orientation and averaged first within genes, then across genes.

**Supplementary Figure S5** Molecular sensitivity and conservation around transcription end sites. Mean within-region fractional ranks (0 to 1) are aligned in transcriptional orientation and averaged first within genes, then across genes.

**Supplementary Figure S6** Spatial autocorrelation of molecular sensitivity and evolutionary conservation. Median autocorrelations across reference genes at distances of 25, 100 and 500 bp.

**Supplementary Figure S7** Overlap of high-sensitivity positions between molecular tracks. Observed overlap between the highest-scoring deciles is divided by expected overlap, calculated as the product of the two high-score fractions.

**Supplementary Figure S8** Molecular sensitivity and evolutionary conservation near the proposed start and stop codons of *LINC03112* and *LINC01278*. Scores are expressed as empirical percentiles relative to the corresponding translation boundaries of 100 protein-coding genes in the replication cohort.

**Supplementary Figure S9** Matched-landmark associations after restricting repeat content. Effect estimates for the four principal associations in discovery and replication are shown for all eligible genes and for genes with repeat fractions ≤50% and ≤25%. Homology grouping does not change the effect estimates. Calibrated tests were significant under both H0 and H1.

**Supplementary Figure S10** Calibration of statistical tests accounting for chromosome and homology clustering. Median and maximum nominal two-sided type I error rates and median one-sided error rates at the equivalence boundary are shown across simulated dependency scenarios for each endpoint. The reference line denotes the nominal 5% error rate.

**Supplementary Figure S11** Molecular coding-position contrasts after restricting repeat content. Maximum absolute trinucleotide-standardized contrasts and numbers of molecular tracks meeting equivalence margins of ±0.01 and ±0.02 are shown by gene population and repeat restriction, using calibrated variance-sum tests under H1.

**Supplementary Tables**

**Supplementary Table S1** Genomic and Transcript Characteristics of the 200 Protein-Coding Reference Genes and Homology Groups

**Supplementary Table S2** AlphaGenome Atlas Scorer Metadata and Molecular and Conservation Features Used in the Study

**Supplementary Table S3** Sequence- and Conservation-Balanced Primary Landmark Comparisons and Calibrated Statistics

**Supplementary Table S4** Coding-Position Contrasts and Equivalence Statistics

**Supplementary Table S5.** Integrated Local Architecture and Expanded Confirmation Statistics

Compartment codes: C1, proximal minus distal upstream; C2, CDS minus intron; C3, 5′ UTR minus CDS; C4, 3′ UTR minus CDS; C5, proximal minus distal downstream. F1, landmark enrichment; F2, paired landmark contrasts; F3, isolated translation-boundary local contrasts; F4, near-minus-far translation-boundary local contrasts.

**Supplementary Table S6** Circular-Shift Landmark Enrichment Statistics with Chromosome-Block and Homology-Group Sensitivity Analyses

**Supplementary Table S7** Reproducibility of Molecular Sensitivity and Conservation Profiles between Reference Cohorts

**Supplementary Table S8** Candidate ORF Coordinates, Nucleotide and Protein Sequences, and Transcript-Level Recovery

**Supplementary Table S9** Molecular Sensitivity and Conservation around Candidate Translation Landmarks and Reference Gene-Level Benchmarks

**Supplementary Table S10** Molecular Sensitivity and Evolutionary Conservation within Candidate ORFs and Surrounding Sequences

**Supplementary Table S11** Predicted Coding Consequences and Molecular Features of Single-Nucleotide Substitutions within the Two Candidate ORFs

**Supplementary Table S12** Mean Molecular Sensitivity and Conservation Scores by Predicted Coding Consequence

**Supplementary Table S13** Repeat-Content and Homology Sensitivity of Primary Landmark and Coding-Position Findings

**Supplementary Table S14** Balanced Regional Comparisons

**Supplementary Table S15.** Integrated Candidate ORF Assessment and Empirical Reference Distributions

Empirical percentiles are fractions averaged across reference regions; H0 and H1 percentiles use equal homology-component weighting.

**Supplementary Table S16** Crossed-Dependency Null Calibration and Source Provenance

**Supplementary Table S17** Validated Expanded Dataset Manifest and Alternative Homology Definitions

**Supplementary Table S18.** Reference Activity Balancing, Molecular Sensitivity Contrasts, Calibrated Inference and Distributional Diagnostics

**Supplementary Table S19.** Candidate ORF Local Activity Support, Balancing Feasibility and Descriptive Sensitivity Contrasts
