## Supplementary Figures for "AlphaGenome-Predicted Molecular Sensitivity Characterizes Human Gene Architecture Beyond Sequence Composition and Evolutionary Conservation"

### Figure S1

#### A. *COMTD1*

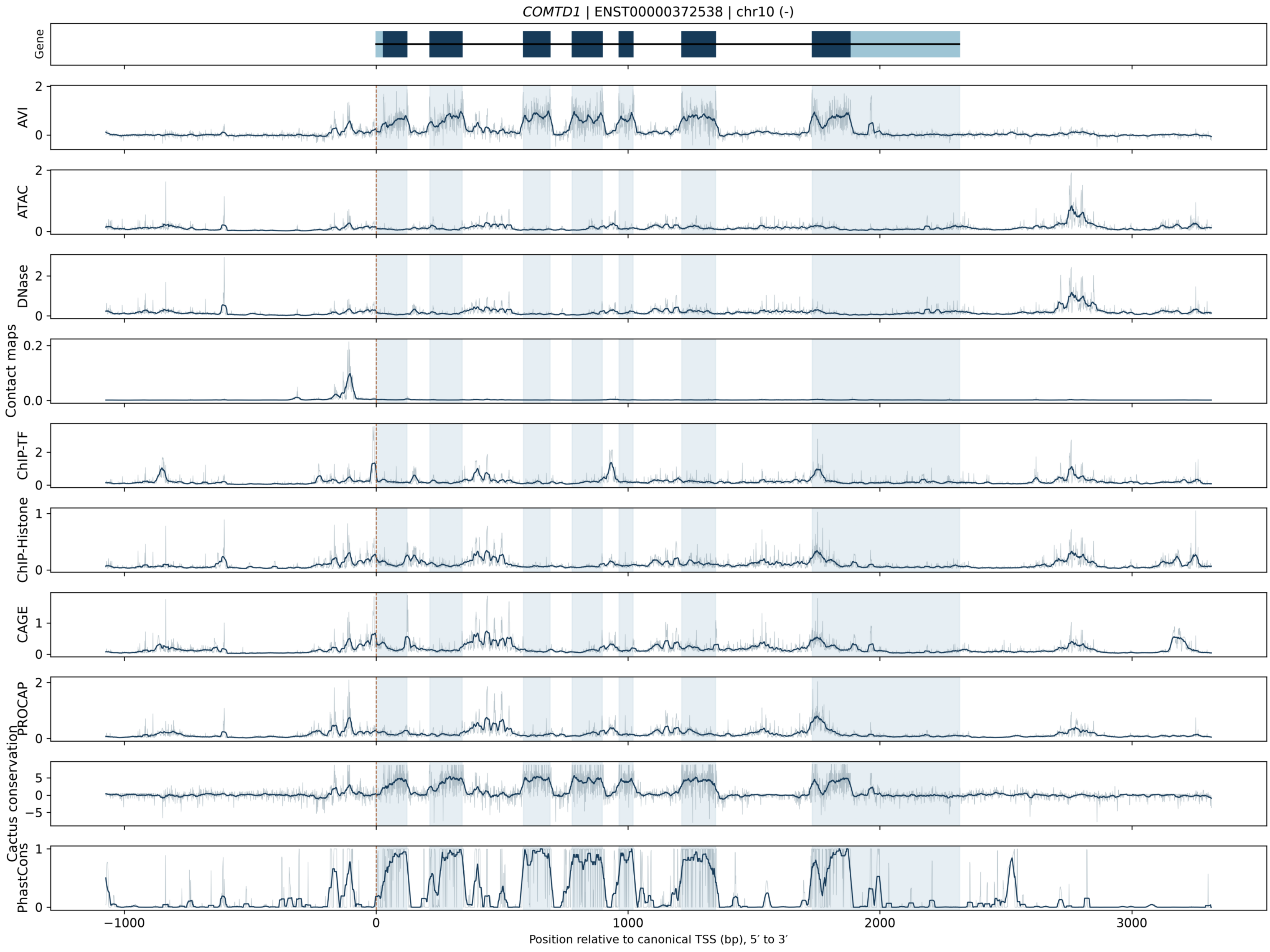


#### B. *SPMIP10*

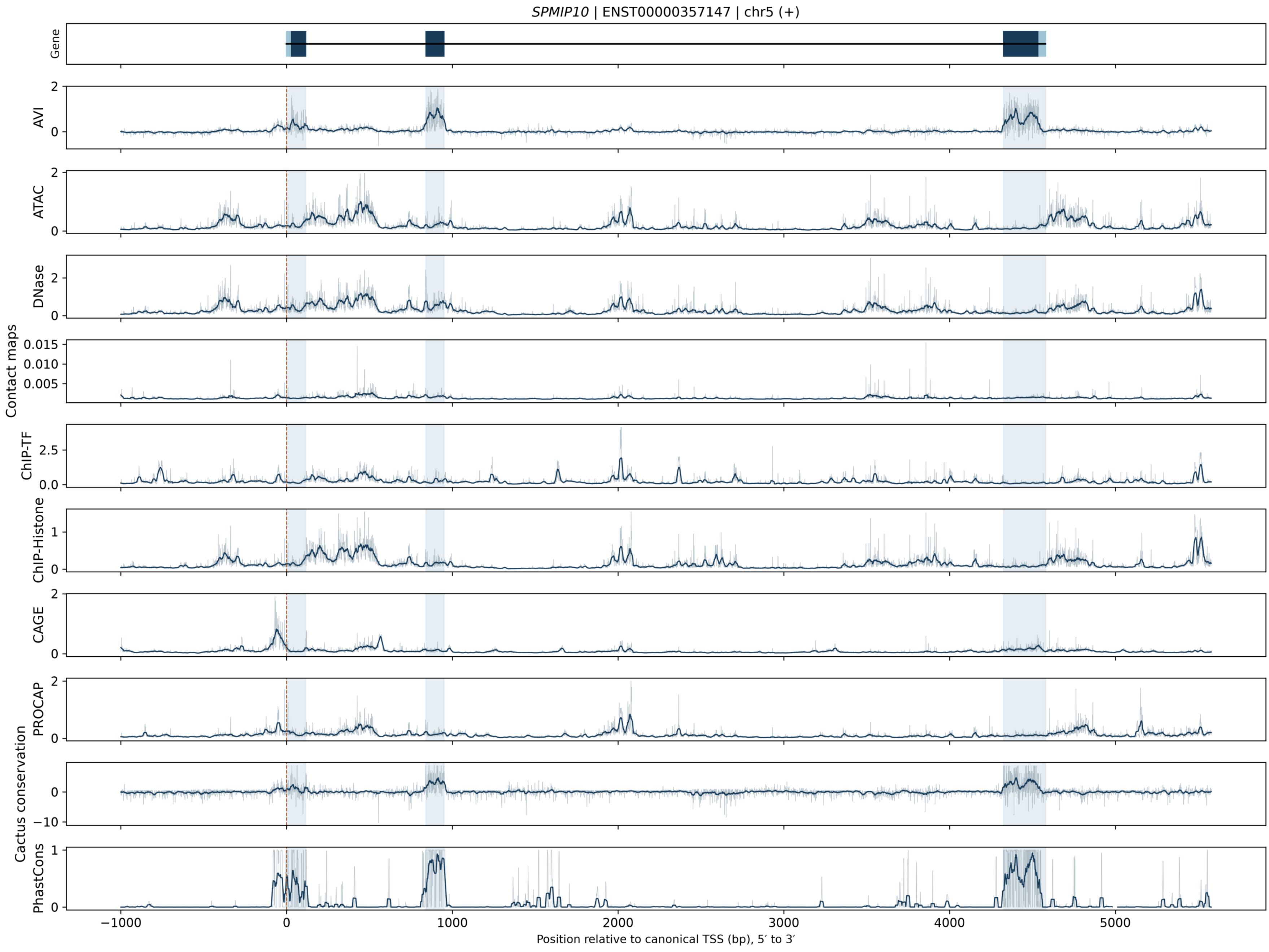


#### C. *VPS37D*

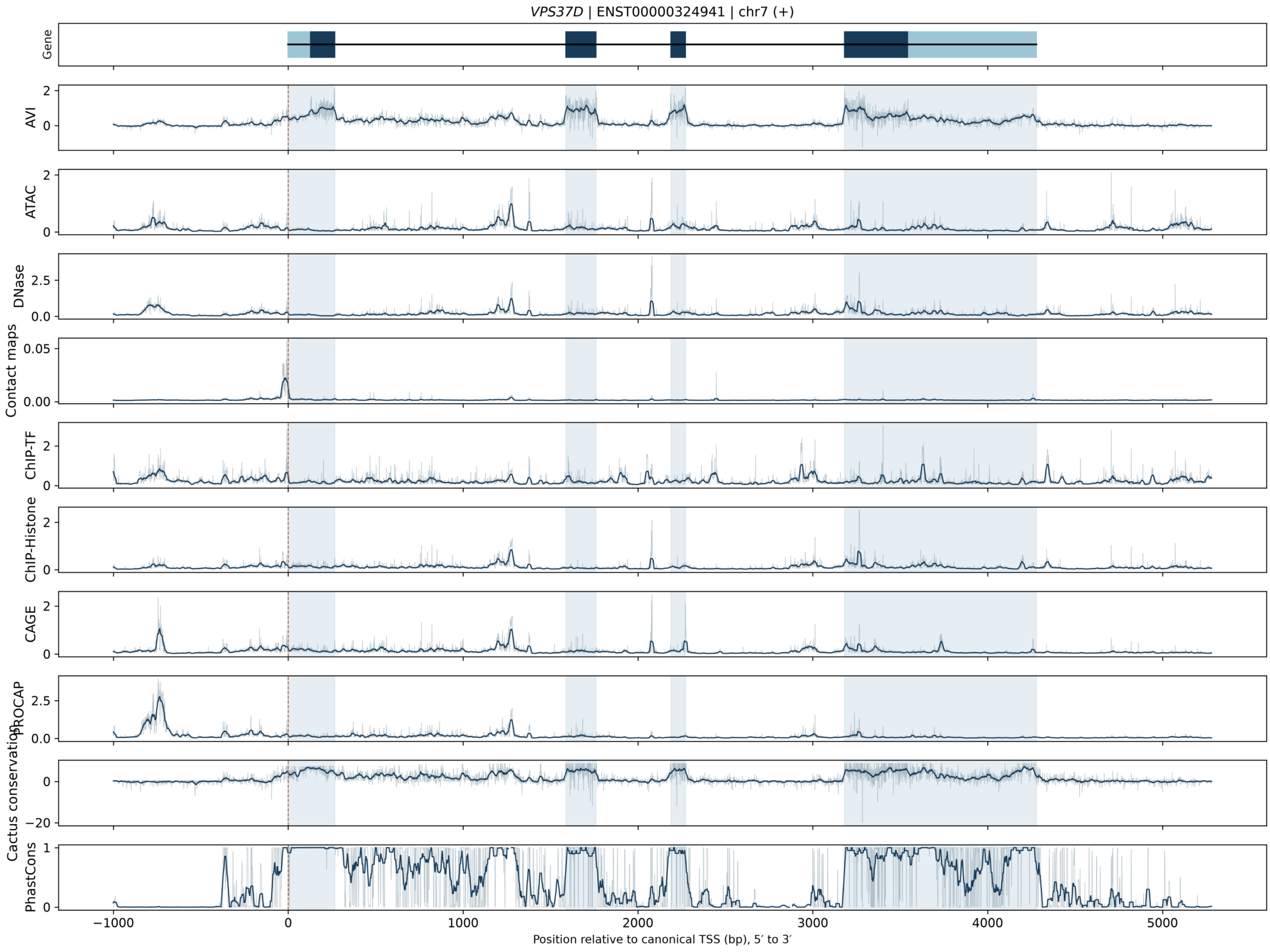

### Figure S2

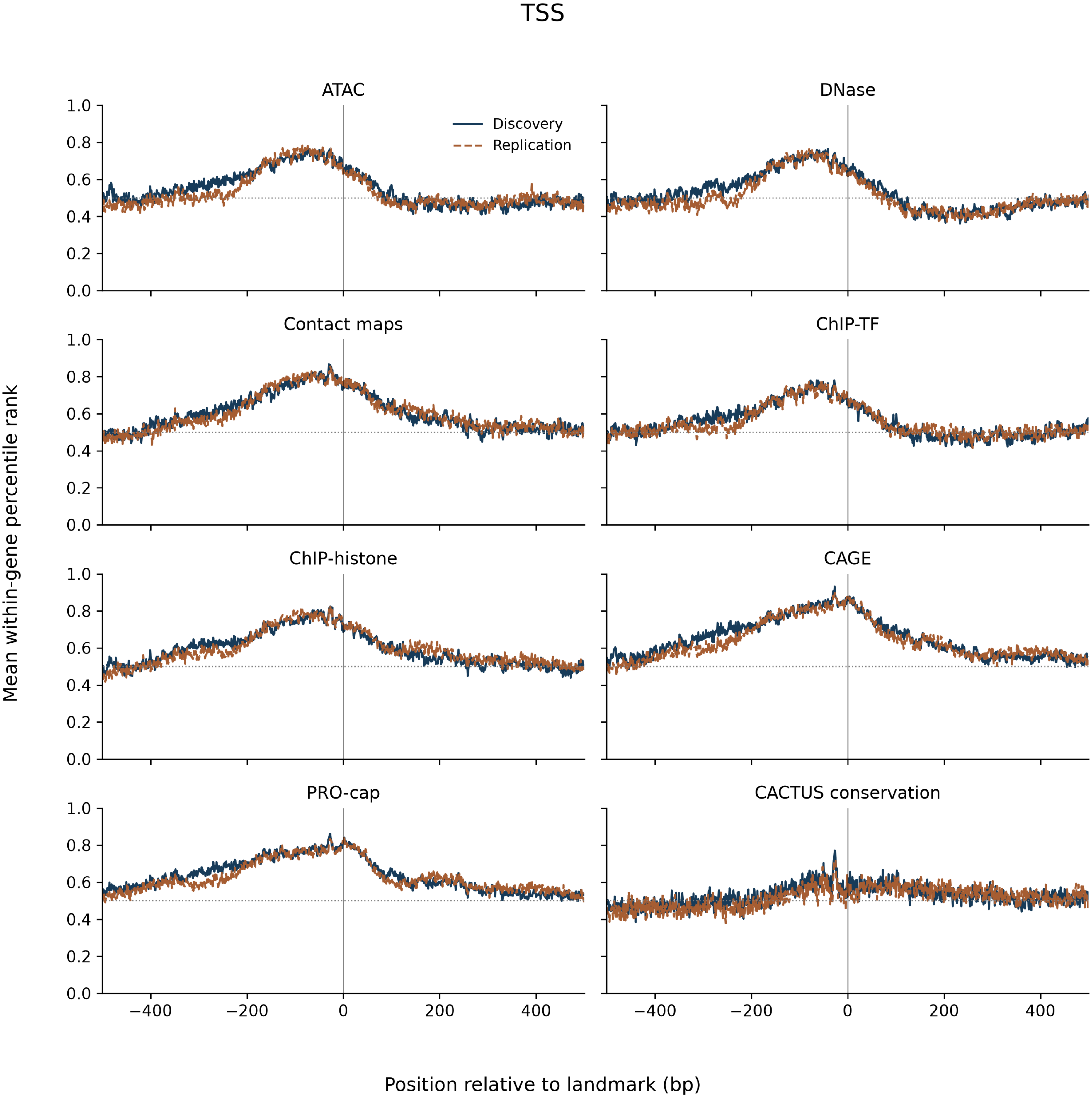

TSS
Mean within-gene percentile rank
Position relative to landmark (bp)
ATAC
Discovery
Replication
DNase
Contact maps
ChIP-TF
ChIP-histone
CAGE
PRO-cap
CACTUS conservation
1.0
0.8
0.6
0.4
0.2
0.0
−400
−200
0
200
400

### Figure S3

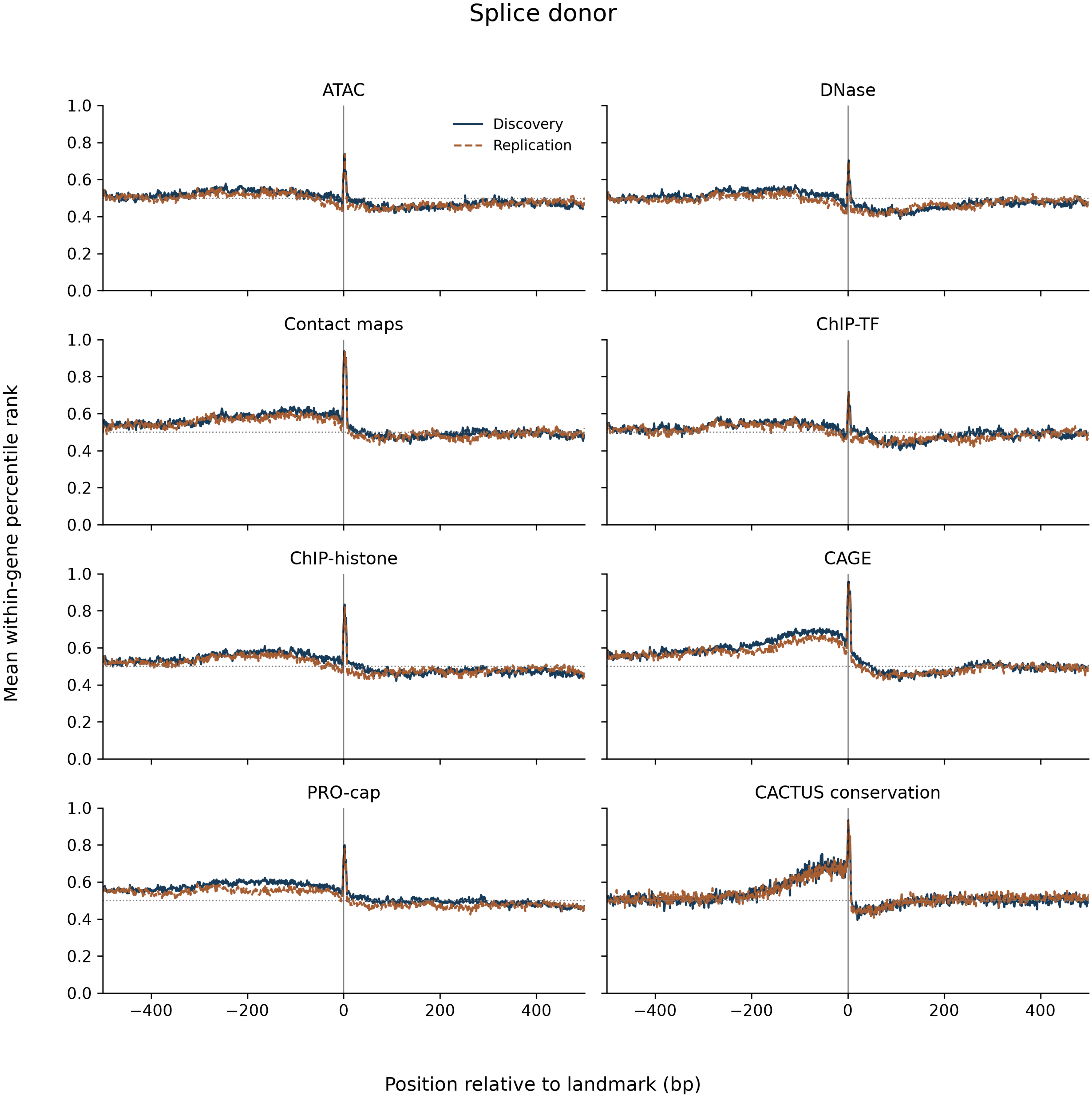


Splice donor
Mean within-gene percentile rank
Position relative to landmark (bp)
ATAC
Discovery
Replication
DNase
Contact maps
ChIP-TF
ChIP-histone
CAGE
PRO-cap
CACTUS conservation
1.0
0.8
0.6
0.4
0.2
0.0
−400
−200
0
200
400

### Figure S4

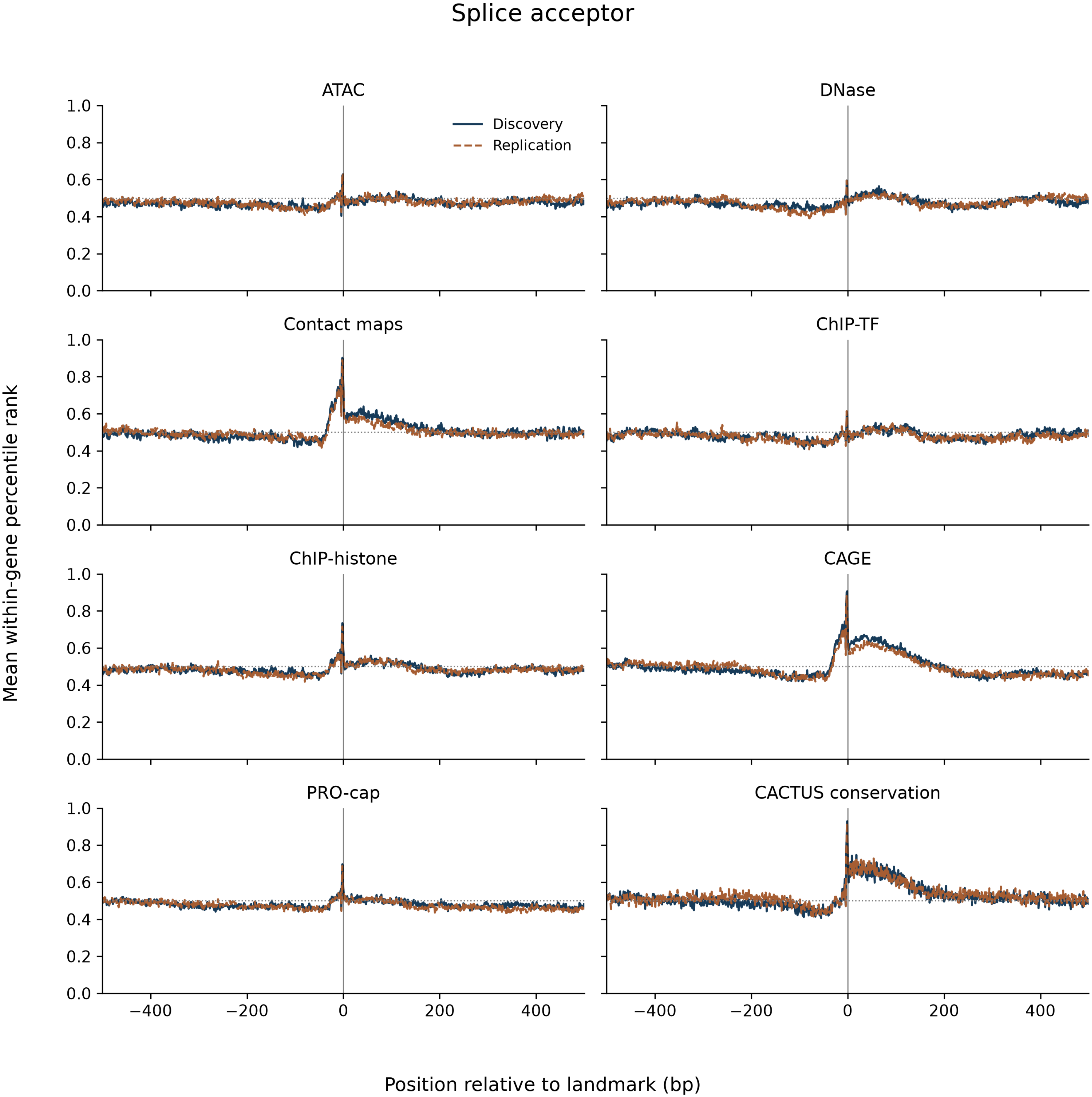


Splice acceptor
Mean within-gene percentile rank
Position relative to landmark (bp)
ATAC
Discovery
Replication
1.0
0.8
0.6
0.4
0.2
0.0
DNase
Contact maps
1.0
0.8
0.6
0.4
0.2
0.0
ChIP-TF
ChIP-histone
1.0
0.8
0.6
0.4
0.2
0.0
CAGE
PRO-cap
1.0
0.8
0.6
0.4
0.2
0.0
−400 −200 0 200 400
CACTUS conservation
−400 −200 0 200 400

### Figure S5

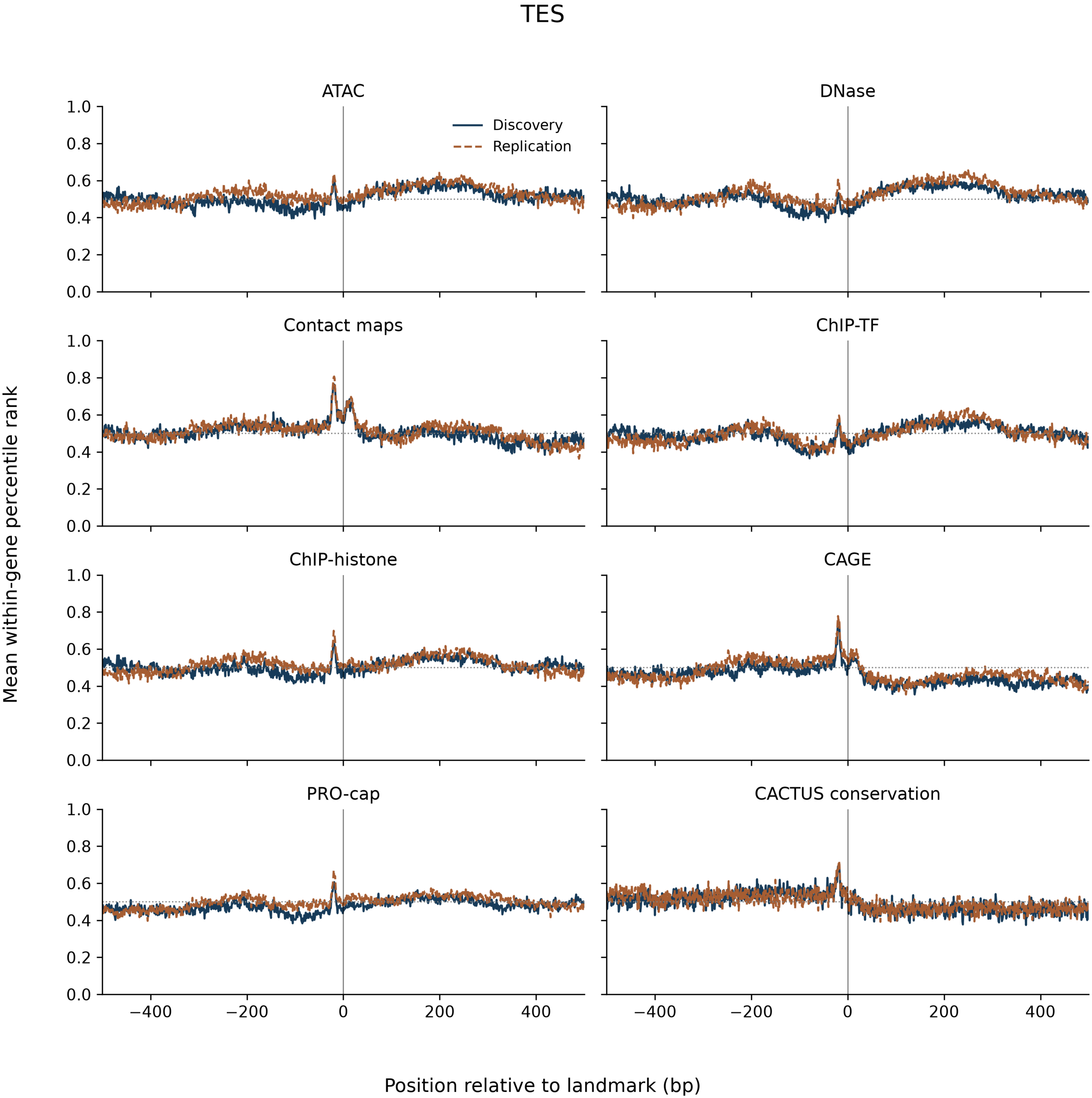

TES
Mean within-gene percentile rank
Position relative to landmark (bp)
ATAC
Discovery
Replication
1.0
0.8
0.6
0.4
0.2
0.0
DNase
Contact maps
1.0
0.8
0.6
0.4
0.2
0.0
ChIP-TF
ChIP-histone
1.0
0.8
0.6
0.4
0.2
0.0
CAGE
PRO-cap
1.0
0.8
0.6
0.4
0.2
0.0
−400
−200
0
200
400
CACTUS conservation
−400
−200
0
200
400

### Figure S6

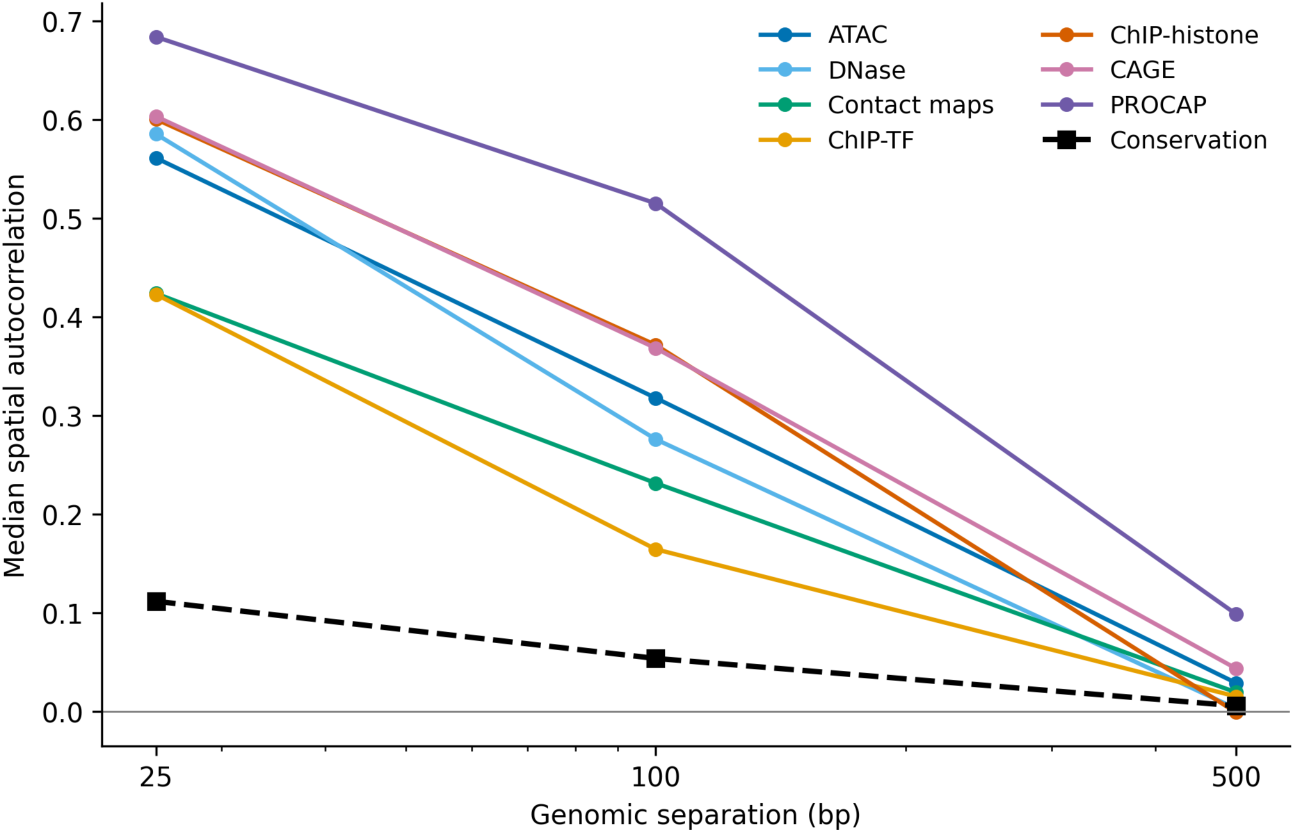

Median spatial autocorrelation
0.7
0.6
0.5
0.4
0.3
0.2
0.1
0.0
25
100
500
Genomic separation (bp)
ATAC
DNase
Contact maps
ChIP-TF
ChIP-histone
CAGE
PROCAP
Conservation

### Figure S7

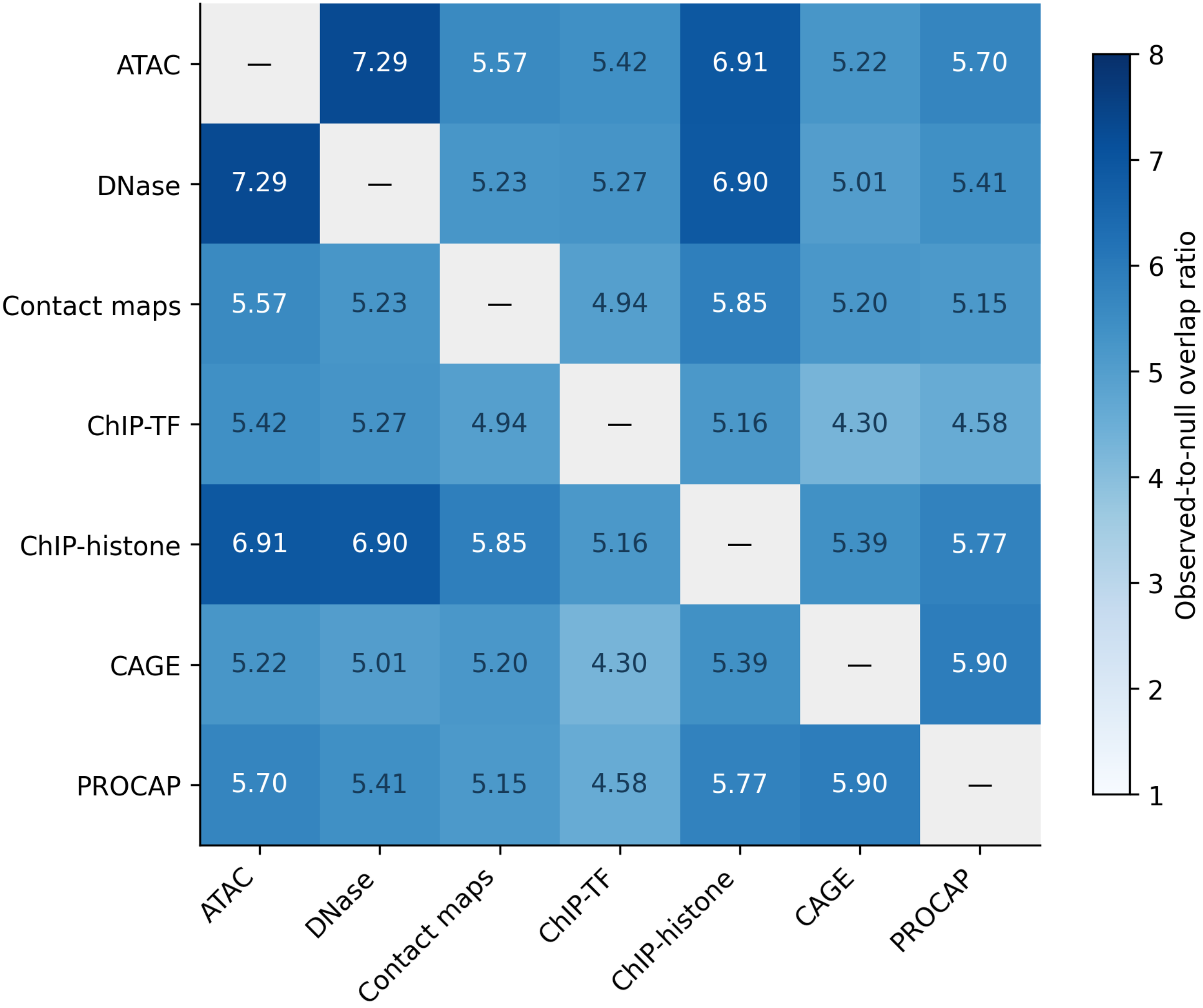


ATAC — 7.29 5.57 5.42 6.91 5.22 5.70
DNase 7.29 — 5.23 5.27 6.90 5.01 5.41
Contact maps 5.57 5.23 — 4.94 5.85 5.20 5.15
ChIP-TF 5.42 5.27 4.94 — 5.16 4.30 4.58
ChIP-histone 6.91 6.90 5.85 5.16 — 5.39 5.77
CAGE 5.22 5.01 5.20 4.30 5.39 — 5.90
PROCAP 5.70 5.41 5.15 4.58 5.77 5.90 —
ATAC
DNase
Contact maps
ChIP-TF
ChIP-histone
CAGE
PROCAP
8
7
6
5
4
3
2
1
Observed-to-null overlap ratio

### Figure S8

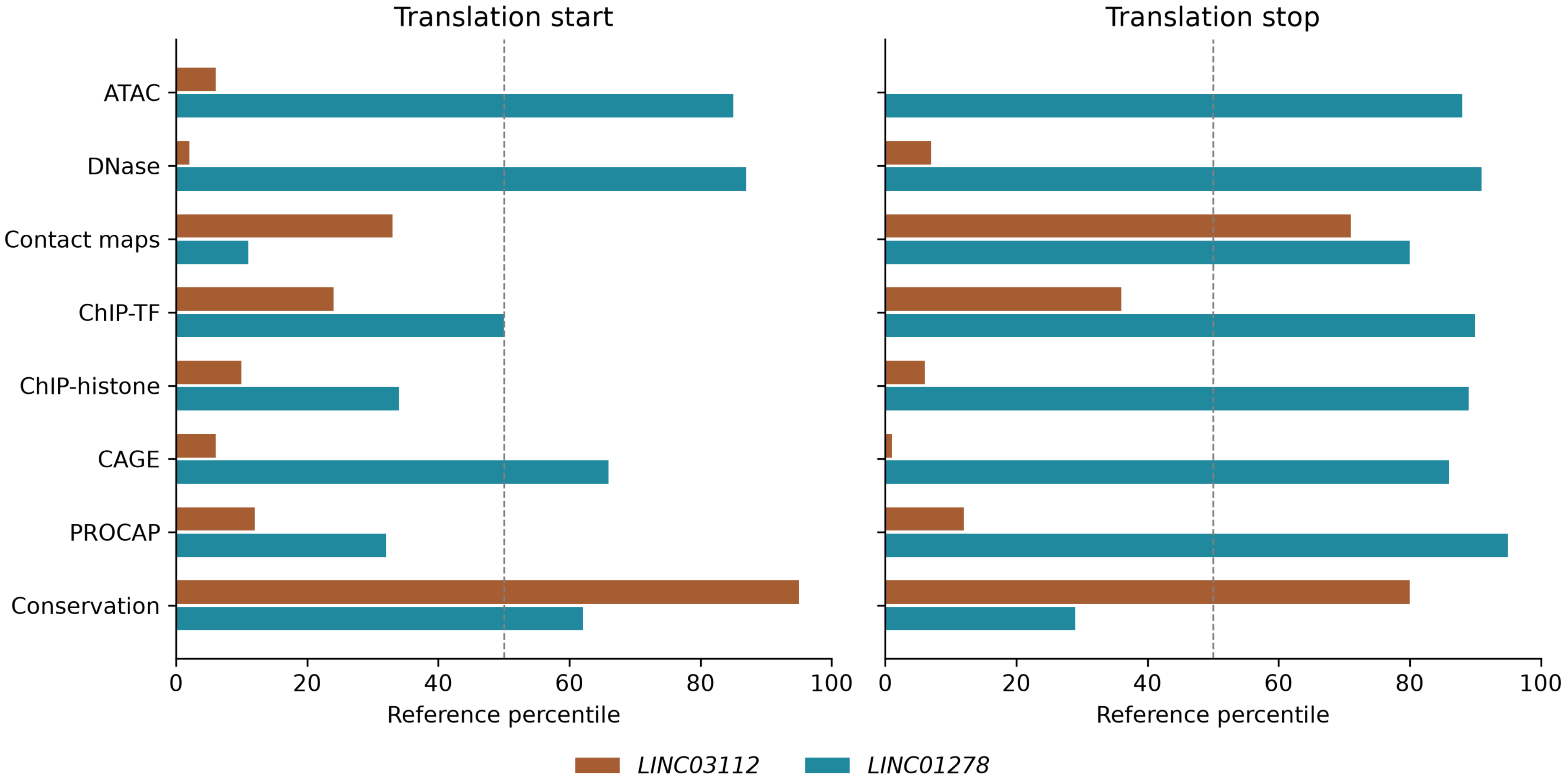

Translation start
Translation stop
ATAC
DNase
Contact maps
ChIP-TF
ChIP-histone
CAGE
PROCAP
Conservation
0 20 40 60 80 100
Reference percentile
0 20 40 60 80 100
Reference percentile
*LINC03112*
*LINC01278*

### Figure S9

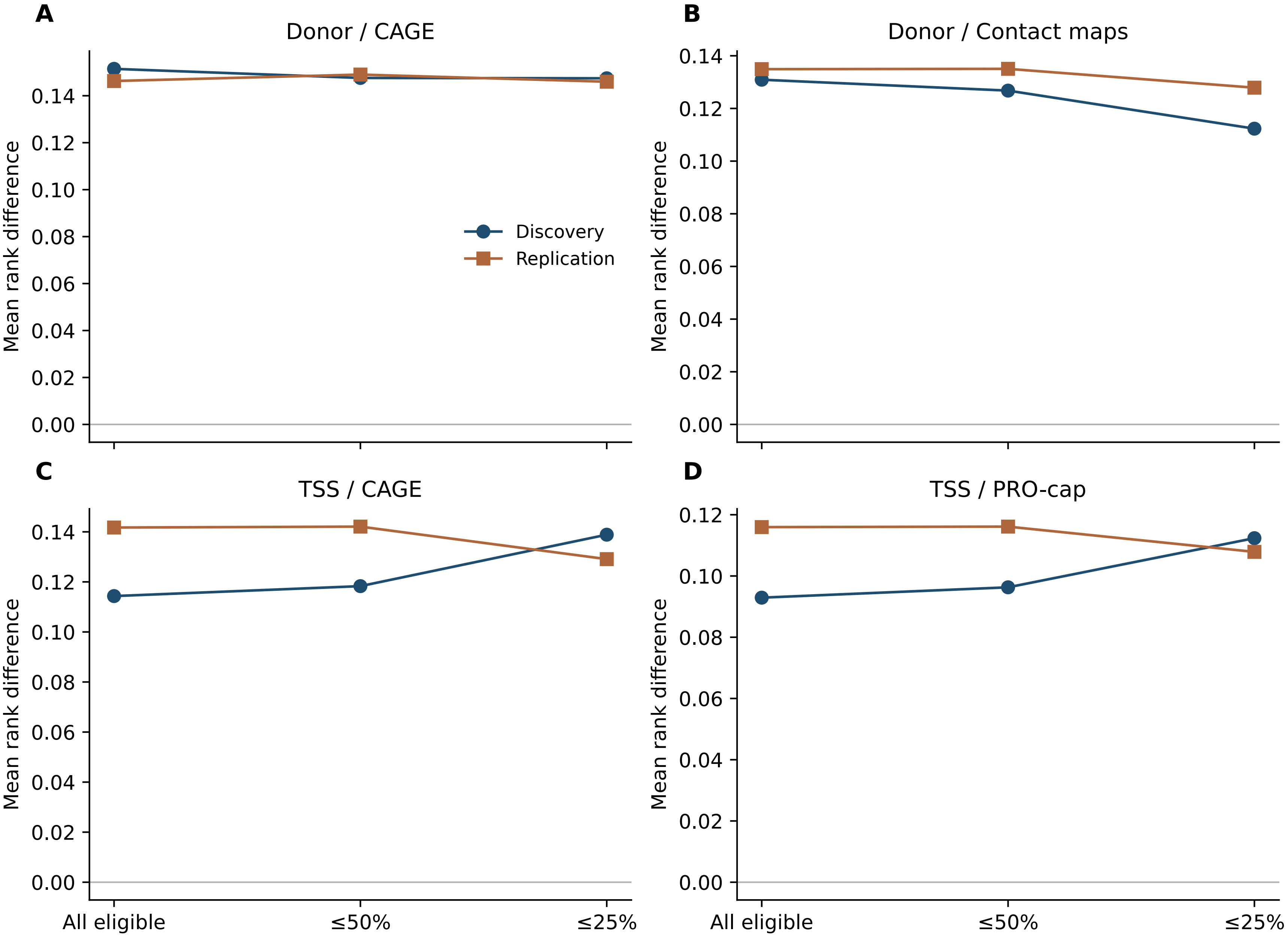


A
Donor / CAGE
Mean rank difference
0.14
0.12
0.10
0.08
0.06
0.04
0.02
0.00
Discovery
Replication
B
Donor / Contact maps
Mean rank difference
0.14
0.12
0.10
0.08
0.06
0.04
0.02
0.00
C
TSS / CAGE
Mean rank difference
0.14
0.12
0.10
0.08
0.06
0.04
0.02
0.00
All eligible
≤50%
≤25%
D
TSS / PRO-cap
Mean rank difference
0.12
0.10
0.08
0.06
0.04
0.02
0.00
All eligible
≤50%
≤25%

### Figure S10

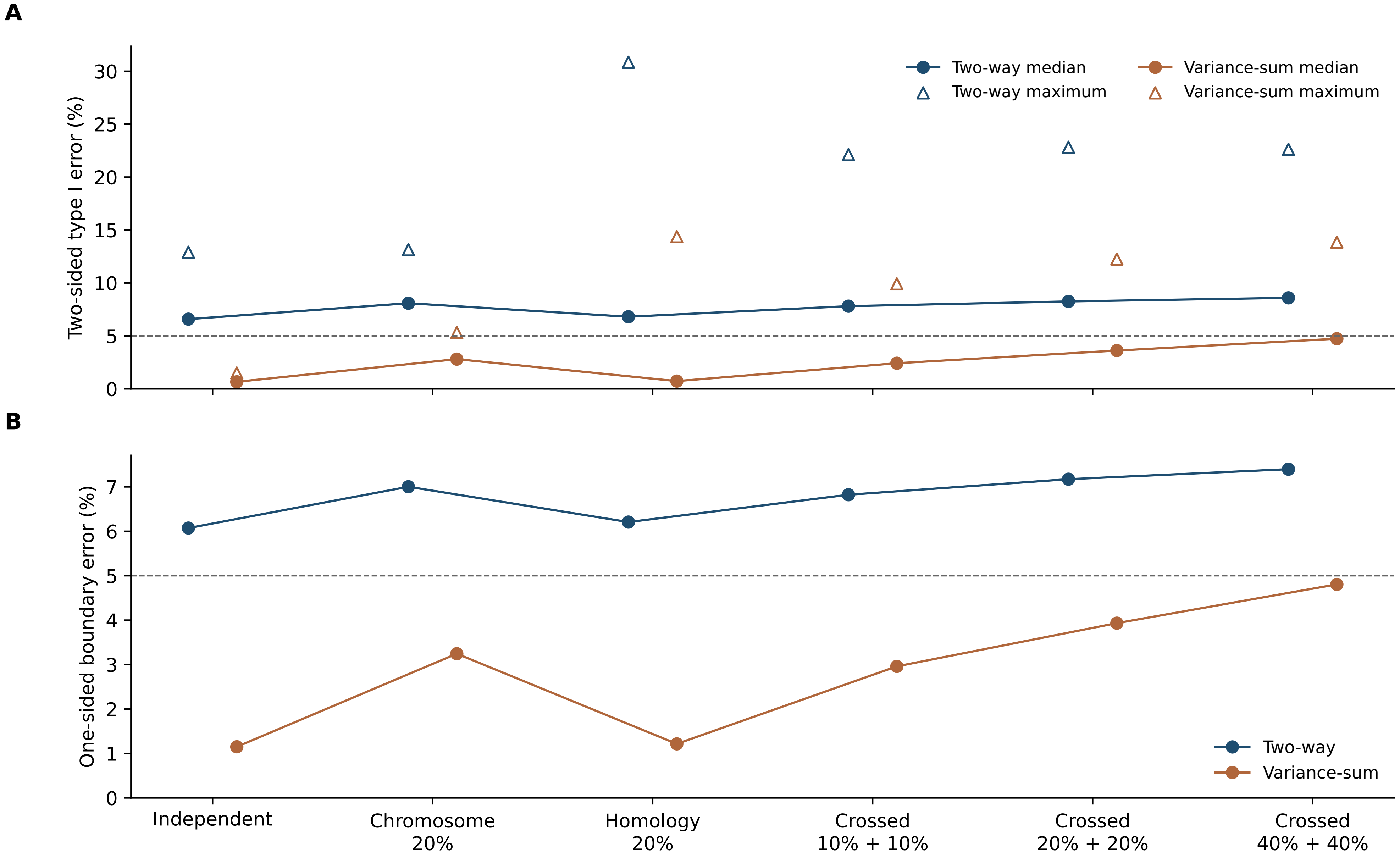


A
Two-sided type I error (%)
0
5
10
15
20
25
30
Two-way median
Two-way maximum
Variance-sum median
Variance-sum maximum
B
One-sided boundary error (%)
0
1
2
3
4
5
6
7
Two-way
Variance-sum
Independent
Chromosome 20%
Homology 20%
Crossed 10% + 10%
Crossed 20% + 20%
Crossed 40% + 40%

### Figure S11

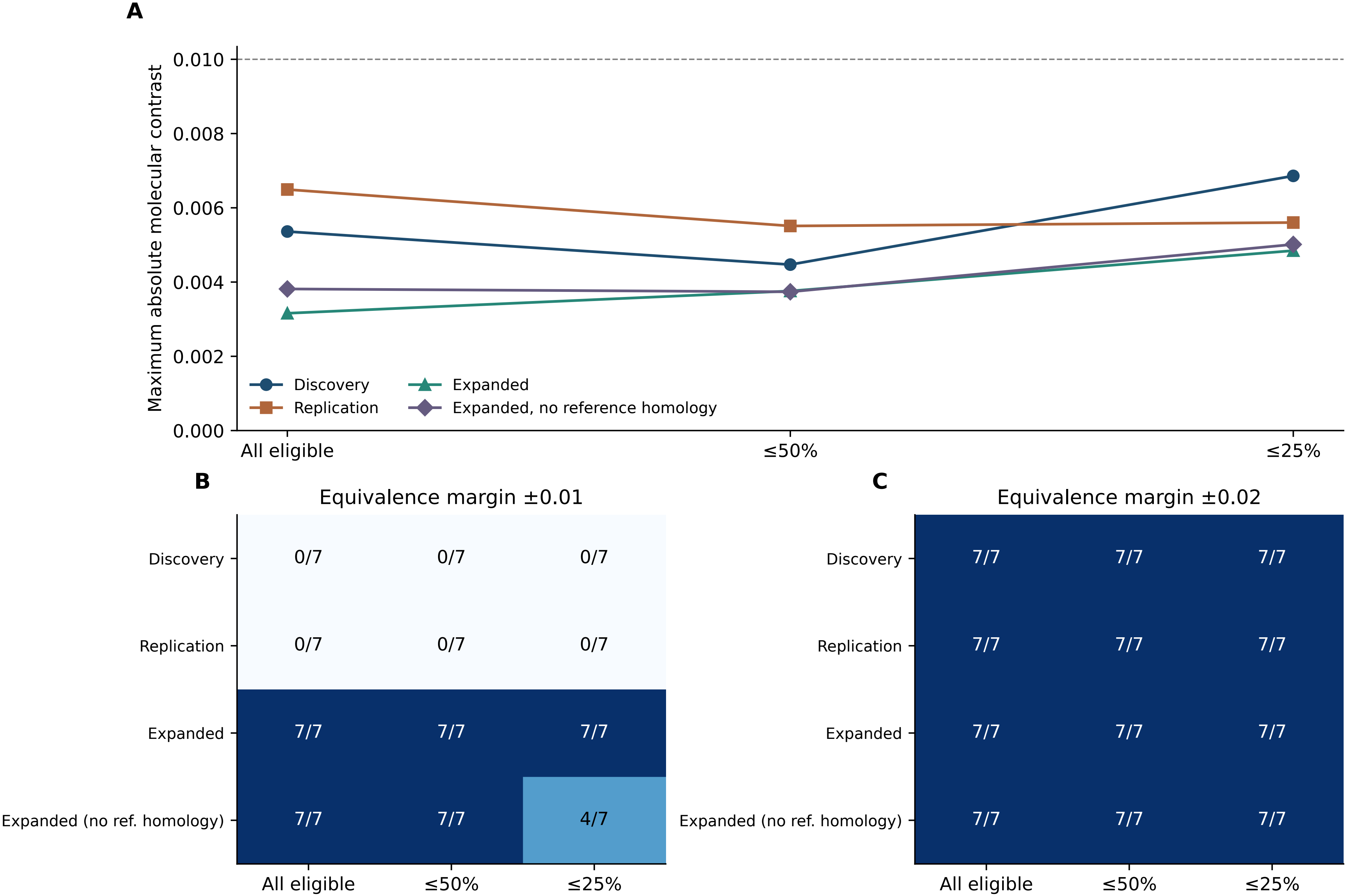


A
Maximum absolute molecular contrast
0.010
0.008
0.006
0.004
0.002
0.000
Discovery
Replication
Expanded
Expanded, no reference homology
All eligible
≤50%
≤25%
B
Equivalence margin ±0.01
Discovery 0/7 0/7 0/7
Replication 0/7 0/7 0/7
Expanded 7/7 7/7 7/7
Expanded (no ref. homology) 7/7 7/7 4/7
All eligible ≤50% ≤25%
C
Equivalence margin ±0.02
Discovery 7/7 7/7 7/7
Replication 7/7 7/7 7/7
Expanded 7/7 7/7 7/7
Expanded (no ref. homology) 7/7 7/7 7/7
All eligible ≤50% ≤25%
